# Soft interactions in crowded intracellular environments stabilize the metastable state of proteins

**DOI:** 10.64898/2026.12.07.772125

**Authors:** Elisa Rioual, Teppei Ikeya, Shuto Kubo, Seito Kato, Ryoma Tagishi, Joanna Trylska, Yuji Sugita, Yutaka Ito

## Abstract

The cell provides a crowded and heterogeneous environment for biomolecules, which significantly influences their structure, dynamics, stability, and function. To understand the stabilization mechanism of the metastable open-core conformation of the B1 domain of streptococcal protein G (GB1) observed in living Sf9 cells by in-cell NMR, we performed NMR analyses and molecular dynamics (MD) simulations with two chemically distinct crowders, bovine serum albumin (BSA) and Ficoll. Transferred cross-saturation revealed that both crowders contact almost the same surface of GB1. Nevertheless, GB1 with BSA showed the structure and backbone dynamics similar to those in Sf9 cells. With Ficoll, GB1 remained in a closed-core conformation, and its rotational correlation time increased as in glycerol solution. Indeed, in all-atom MD simulations with BSA or Ficoll-like crowders, revealed the metastable open-core conformation only with BSA. BSA forms mainly electrostatic contacts with GB1, particularly with the open-core conformations, whereas Ficoll-like crowders form contacts with GB1 mainly through their hydroxyl groups. The differences in GB1 structure and dynamics between BSA and Ficoll, together with in-cell NMR results, highlight the role of soft interactions in modulating protein behavior in cells.

---

The cellular environment is a complex, dynamic, and heterogeneous mixture in which macromolecules are present at a total concentration of 300–400 mg/mL.^1, 2^ Previous research, including NMR and molecular dynamics (MD) simulations, has shown that these effects influence the folding stability^3–9^, dynamics,^10^ diffusion,^11^ hydration^12^ of proteins and various interactions.^13, 14^ Because these mechanisms may act in concert, it is difficult to identify the factors primarily responsible for changes in protein behavior in cells.

NMR spectroscopy of macromolecules in living cells (in-cell NMR)^15^ is the only method capable of analyzing the structure and dynamics of proteins under the intracellular environment at atomic resolution. However, in-cell structure analysis remains technically challenging, and only a limited number of protein structures have been reported.^16–19^ Among them, the B1 domain of streptococcal protein G (GB1) has been structurally characterized in dilute solution and in several cellular systems, including *E. coli*,^17^ Sf9 insect cells,^18^ and cultured human cells.^19^ In particular, unlike the compact structure in dilute solution (hereafter referred to as the “closed-core conformation”), the structure in Sf9 showed that the α-helix is tilted away from the β-sheet, giving rise to a more open conformation (hereafter referred to as the “open-core conformation”). However, it remains unclear what factors in cells favor the open-core conformation.^17, 18^

Simplified model systems that reproduce selected features of the cellular environment can therefore help address this challenge. Synthetic polymers and proteins have been used as crowding agents in both experiments^4, 14^ and computational studies.^20–24^ Bovine serum albumin (BSA) and Ficoll are commonly used crowders with distinct physicochemical properties.^4, 10, 14, 25^ BSA is a globular protein that interacts nonspecifically with other proteins.^4, 21^ Ficoll is a highly branched polysaccharide, generally considered to exert primarily excluded-volume effects although soft interactions with proteins have also been observed.^26, 27^ We therefore performed NMR studies with BSA and Ficoll to understand how these crowders affect GB1 structure and dynamics. Since NMR data generally reflect ensemble-averaged properties, MD simulations complement NMR results and help to interpret the experimentally observed conformations and dynamics in terms of the underlying molecular interactions and their time evolution (Figure 1a).^4, 14, 20–22^

**Figure 1.**
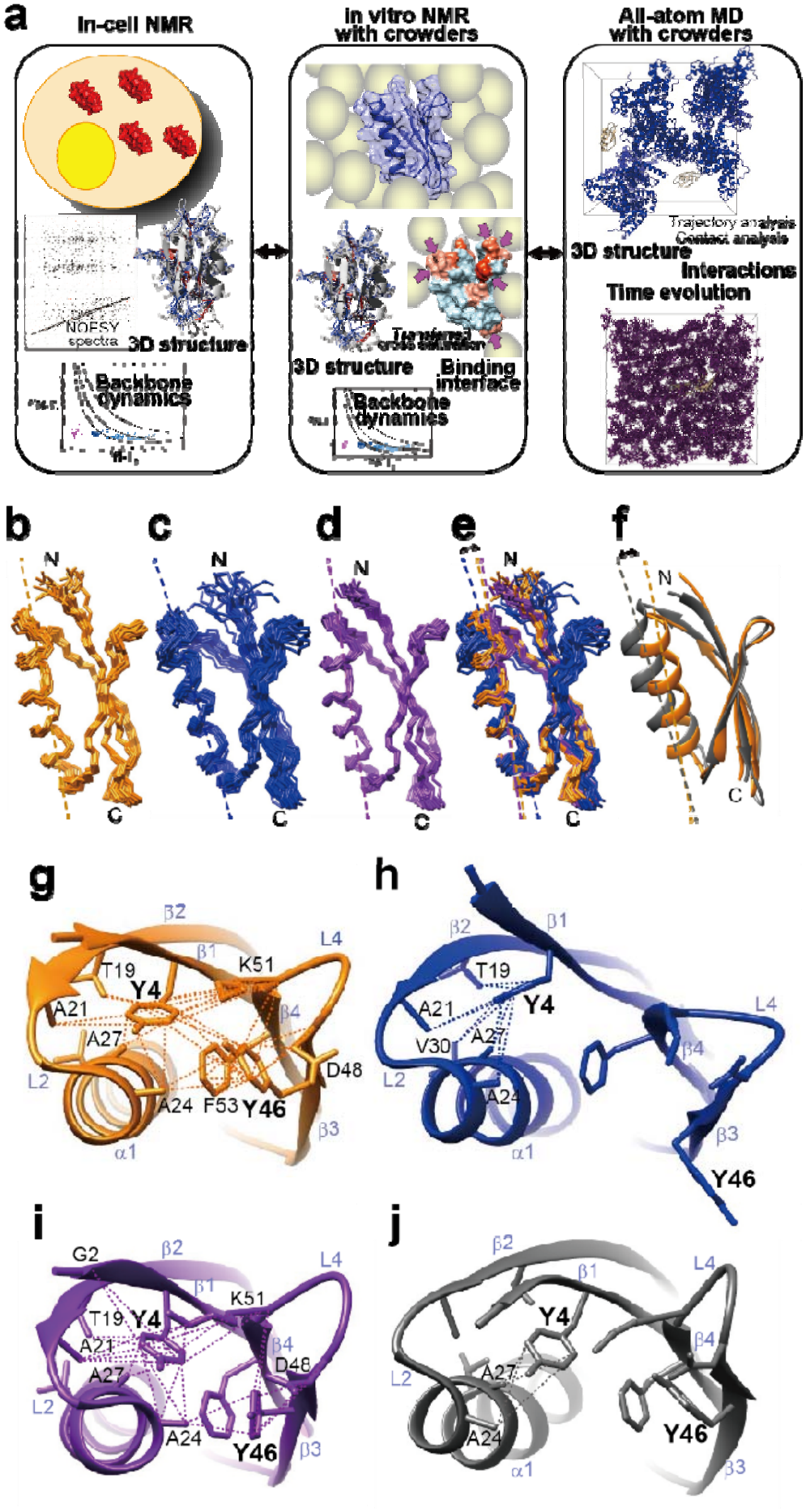
(**a**) Scheme of the structure and dynamics analyses of proteins in crowding environments by combining NMR and MD. Superposition of the backbone heavy atoms of the 20 final structures of GB1 in dilute solution (**b**), with BSA (**c**), and with Ficoll PM70 (**d**). (**e**) Best fit superposition of the β-sheet regions of the three ensembles. (**f**) Representative structures of GB1 in dilute solution (orange) and in living Sf9 cells (PDB ID: 5Z4B, gray).^18^ The dashed lines indicate the axis tilt of α1 helix. NOE patterns (dotted lines) from the side chains of Y4 and Y46 in dilute solution (**g**), with BSA (**h**), with Ficoll PM70 (**i**) and in living Sf9 cells (**j**) are shown.^18^

BSA at a concentration of 300 mg/mL induced small chemical shift changes of cross peaks in the NMR spectra, whereas Ficoll PM70 (300 mg/mL) caused much smaller changes (**Figure S1**). The 3D structures of GB1 under these three conditions were determined with NOE-derived distance restraints and backbone torsion angle restraints (**Figures 1b, 1c, 1d** and **Table S1;** PDB ID: 48ID, 48IT, 48IU). With BSA, the helix α1 was positioned farther away from strands β3 and β4 than in dilute solution (**Figure 1e**), resembling the displacement in living Sf9 cells (**Figure 1f**). ^18^ In contrast, the structure of GB1 with Ficoll PM70 was almost identical to that in dilute solution (**Figure 1e**). At the interface between the β-sheet and α1 of GB1 with BSA, only limited NOE networks were identified (**Figures 1h** and **S2**), similar to that observed in Sf9 cells (**Figure 1j**).^18^ In dilute solution or with Ficoll PM70, more extensive NOE networks were found (**Figures 1g**, **1i** and **S2**).

Our in-cell NMR study on *Thermus thermophilus* HB8 TTHA1718 in *E. coli* cells had revealed that, whilst the longitudinal relaxation time (*T*_1_) of backbone ^15^N nuclei remained largely unchanged, the transverse relaxation time (*T*_2_) decreased significantly.^16^ The ^15^N-*T*_1_ and ^15^N-*T*_2_ parameters for GB1 in *E. coli* cells obtained by in-cell NMR experiments showed a very similar trend. Interestingly, when the results were plotted on the theoretical curves showing the relationship between *T*_1_, *T*_2_, the overall rotational correlation time (τ_c_), and the order parameter (*S*^2^) from the model-free analysis,^28^ the in-cell NMR data lay outside the curve for *S*^2^ = 1, confirming a trend of significantly reduced *T*_2_ (**Figure 2**), which presumably reflects transient interactions of GB1 with intracellular high-molecular weight complements.

**Figure 2.**
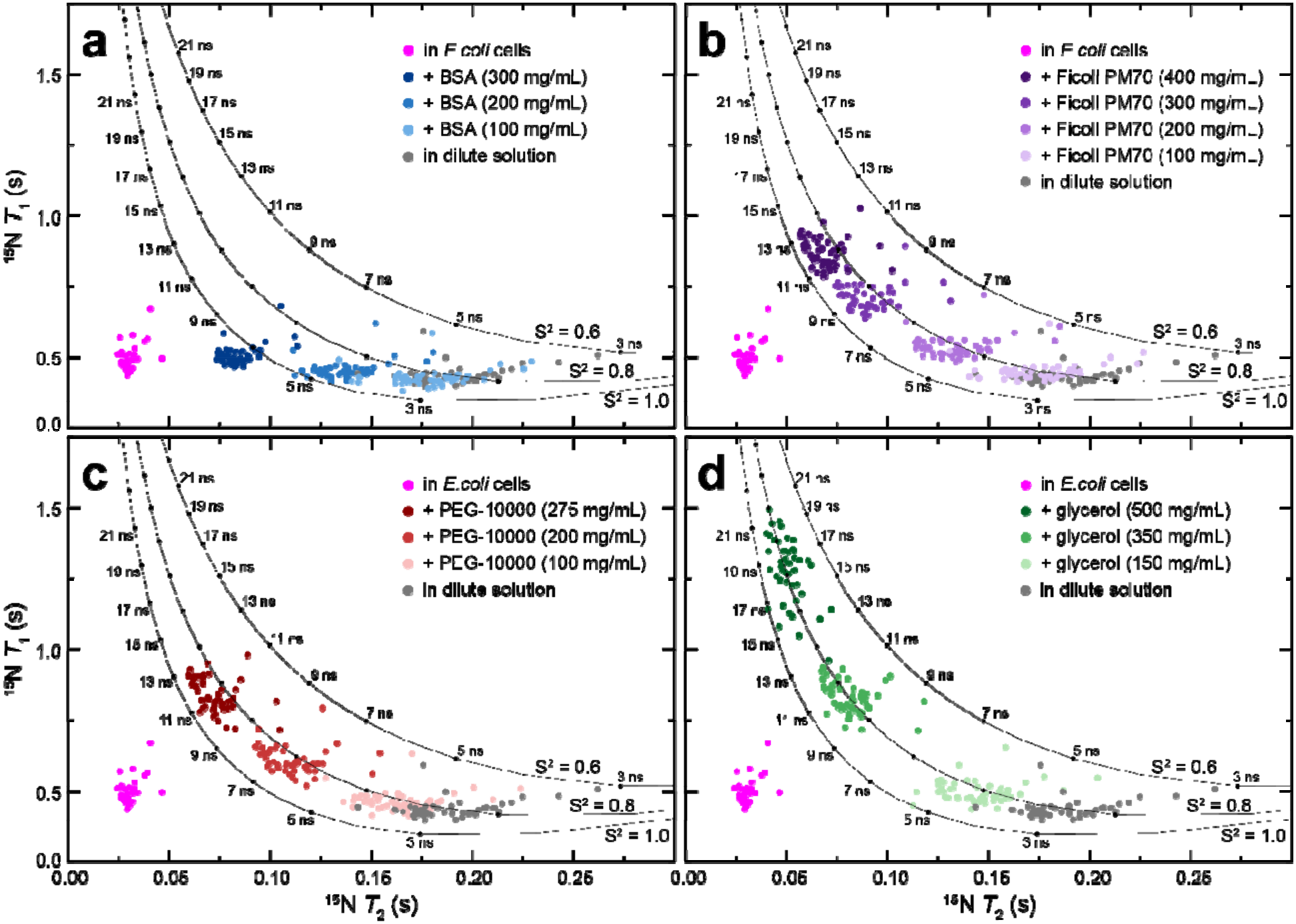
Plots of *T*_1_ and *T*_2_ data of GB1 in *E. coli* cells or in the presence of BSA (**a**), Ficoll PM70 (**b**), PEG-10000 (**c**), and glycerol (**d**) at various concentrations. The data in dilute solution (gray) and in *E. coli* cells (magenta) are shown in all panels. Theoretical *T*_1_ and *T*_2_ values are represented by curves with τ_c_ ranging between ≈ 3 and 21 ns. The three curves correspond to *S*^2^ = 1.0, 0.8, and 0.6, and the numbers along the curves represent the values of τ_c_ at each point.

Similar ^15^N-relaxation analyses were performed using crowders. The *T*_1_ and *T*_2_ data converged toward the in-cell NMR results as the concentration of BSA increased (**Figure 2a**). In contrast, Ficoll PM70 and PEG-10000 showed a trend similar to that in the presence of glycerol (**Figures 2b, 2c** and **2d**), suggesting that the main effect of Ficoll PM70 and PEG-10000 on GB1 relaxation arises from an increase in effective solution viscosity.^29^

Transferred cross-saturation experiments (TCS)^30^ were carried out to identify the GB1 surface contacting BSA or Ficoll PM70. The interaction surface on GB1 did not differ significantly between BSA and Ficoll PM70, with the exception that an intensity reduction at W44, Y46 and D48 in β3 and L4 was observed only with BSA (**Figure 3**).

**Figure 3.**
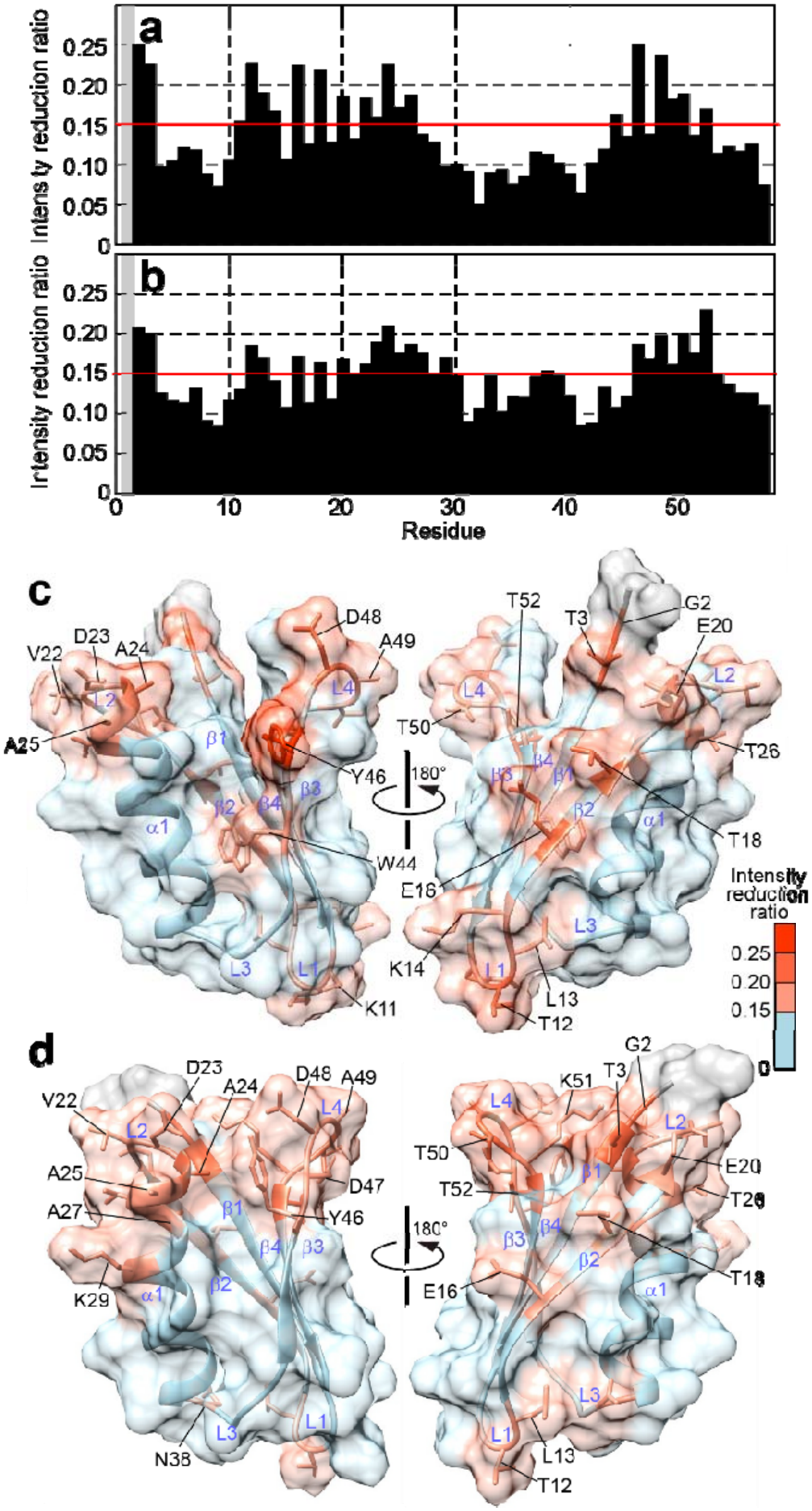
Transferred cross-saturation analysis of ^15^N-GB1 with crowders. Intensity reduction ratio of backbone ^1^H^N^-^15^N correlation cross peaks of GB1 with BSA (**a**), and with Ficoll PM70 (**b**) are shown. The N-terminal residue, for which no peak was observed, is shown in gray. Residues showing significant intensity reduction (> 0.15) in the presence of BSA (**c**) or Ficoll PM70 (**d**) are color-coded according to the degree of reduction.

Next, we performed all-atom MD simulations starting from the open- or closed-core structure in water and in the presence of BSA or Ficoll-like crowders. Since no atomistic model of Ficoll is available, we used a tetra-sucrose model.^27^ Three crowder concentrations (100, 200, and 300 mg/mL, **Table S2** and **Figure S3**) were examined. Three replicate 1 µs simulations were performed for each condition (42 µs of MD in total). GENESIS was used for all MD simulations.^31^

The secondary structures remained similar under all conditions (**Figure S4**). For simulations from the closed-core structure, increasing crowder concentration was accompanied by a decrease in the Cα-RMSD and Cα-RMSF of L1 (**Figures S5** and **S6**), although the radius of gyration did not change. In contrast, simulations from the open-core structure showed no comparable stabilization (**Figures S6** and **S7**). We used the center-of-mass (COM) distance between the N-terminus of α1 and L4 to characterize open-closed core transitions (**Figures S8** and **S9**). In one simulation from the open-core structure at 300 mg/mL BSA, a longer COM distance (∼13.5 Å) persisted for approximately 800 ns, accompanied by increased solvent-accessible surface areas of residues 46 and 48 (**Figures S10** and **S11**). Several residues near the cavity in the open-core structures, including Y4, A24, Y46, and K51, lost some of their mutual contacts, suggesting a metastable, partial core opening in the presence of BSA (**Figures 4** and **S10**). No such metastable open-core structures were observed in dilute solution or with Ficoll-like crowders, where the closed-core conformation remained stable (**Figures S9**, **S11**, **S12**, **S13,** and **S14**).

**Figure 4.**
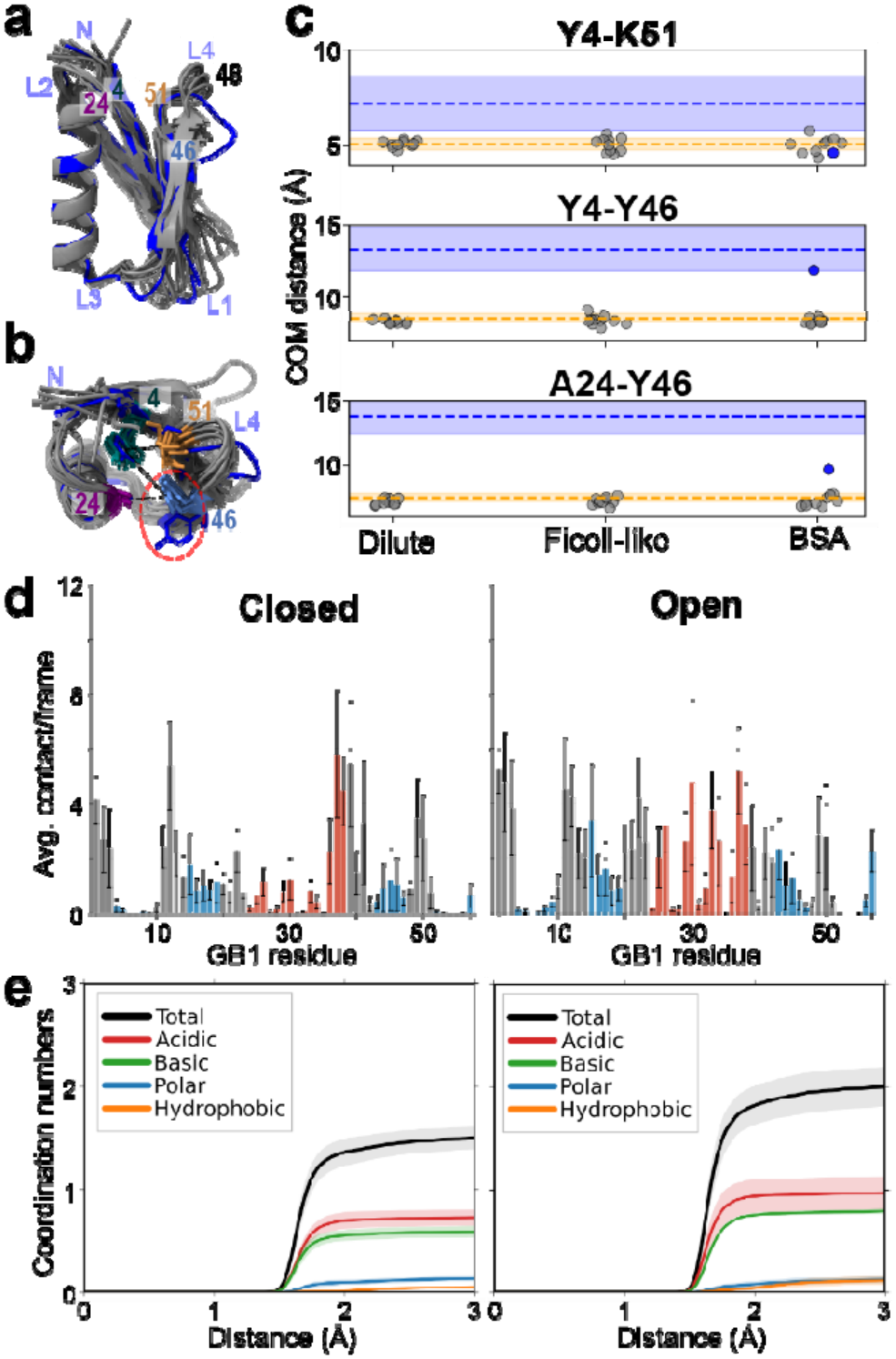
GB1 conformations in dilute and crowded conditions. (**a**) GB1 cluster centroids from all-atom MD simulations in 300 mg/mL BSA, superposed on the helix C_α_ atoms of centroid 1. (**b**) As in (**a**) but rotated by 80°. Black dashed lines between residues mark the distances. (**c**) COM distances corresponding to the distances in (**b**). Dashed lines and shaded regions show the mean ± SD of the NMR-derived ensembles (BSA, blue; dilute, orange). Data for BSA centroid 2 are in blue in (**a-c)**. (**d**) Average number of BSA contacts per GB1 residue ± SEM. (**e**) Coordination number ± SEM of BSA around GB1.

The metastable open-core structures are likely stabilized by residue-level contacts between GB1 and BSA (**Figures 4, S15, S16, S17, S18, and S19**). Coordination numbers^32, 33^ suggest that basic and acidic residues of BSA mediate its proximal interactions with GB1 (**Figure 4**).

Hydrophobic contacts between BSA and the GB1 helix may also contribute (**Figures S10** and **S17**). In contrast, Ficoll-like crowders interact with GB1 mainly through their hydroxyl groups (**Figure S15**).^27^

By combining in-cell NMR, in vitro NMR with crowders and all-atom MD simulations, we found that BSA, but not Ficoll, reproduced the metastable open-core conformation and backbone dynamics of GB1 observed in Sf9 cells. To our knowledge, this is the first application of TCS, originally developed to map specific interactions^30^, to probe GB1 proximity to nonspecific crowders. TCS identified largely overlapping regions on GB1 near both crowders. NMR relaxation data were also consistent with weak, nonspecific interactions between GB1 and the crowders. In MD simulations, a partially open core persisted for approximately 800 ns in a trajectory with BSA, but not with Ficoll-like crowders or in water. The contacts that BSA forms through its charged and hydrophobic residues likely explain this difference. These findings highlight the effects of macromolecular crowding and soft protein–crowder interactions on protein structure and dynamics.

## ASSOCIATED CONTENT

The Supporting Information is available free of charge at https://pubs.acs.org/doi/XX.XXX/jacs.XXXX.

Experimental procedures; supplementary figures and tables; references (PDF)

Video S1. Movies of GB1 with 300 mg/mL BSA, showing the closed-core conformation (MP4)

Video S2. Movies of GB1 with 300 mg/mL BSA, showing the metastable open-core conformation (MP4)

Video S3. Movies of GB1 with 300 mg/mL BSA, showing the transition from Open to Closed core conformation (MP4)

## Author Contributions

The manuscript was written through contributions of all authors. All authors have given approval to the final version of the manuscript.

## Funding Sources

This work was supported by the Funding Program for Core Research for Evolutional Science and Technology (CREST; JPMJCR26T2 to Y.I., JPMJCR21E5 to T.I.) and NBDC (JPMJND2603 to Y.S.) from the Japan Science and Technology Agency (JST), Grants-in-Aid for Scientific Research (JP24K01512 and JP26K01647 to Y.I.) and Scientific Research on Innovative Areas (JP24H01290 to Y.I.) from the Japan Society for the Promotion of Science (JSPS). This work was also supported by MEXT programs (JPMXP1122714694, JPMXP1020230327 to Y.S.) and the Special Postdoctoral Researchers (SPDR) Program of RIKEN (to E.R.). The computation was performed using the facilities of the Research Center for Computational Science, Okazaki, Japan (Project: 25-IMS-C152), Fugaku (ra000003), and RIKEN HOKUSAI BigWaterfall (RB230046). JT acknowledges support from National Science Centre Poland (2022/47/O/NZ1/01933).

## Notes

The authors declare no competing financial interest. The BMRB entry codes are the following: GB1 in BSA: 26382; GB1 in Ficoll: 26383.

## ACKNOWLEDGMENT

The authors acknowledge the use of ChatGPT and Claude to refine the language in this manuscript and to assist in developing scripts for MD trajectory analysis.

## Notes

### Competing Interest Statement

The authors have declared no competing interest.

## REFERENCES

(1) Zimmerman, S. B.; Trach, S. O. Estimation of macromolecule concentrations and excluded volume effects for the cytoplasm of *Escherichia coli*. J. Mol. Biol. 1991, 222 (3), 599–620

(2) Ellis, R. J. Macromolecular crowding: obvious but underappreciated. Trends Biochem. Sci. 2001, 26 (10), 597–604

(3) Inomata, K.; Ohno, A.; Tochio, H.; Isogai, S.; Tenno, T.; Nakase, I.; Takeuchi, T.; Futaki, S.; Ito, Y.; Hiroaki, H. Shirakawa, M. High-resolution multi-dimensional NMR spectroscopy of proteins in human cells. Nature 2009, 458 (7234), 106–109

(4) Miklos, A. C.; Sarkar, M.; Wang, Y.; Pielak, G. J. Protein crowding tunes protein stability. J. Am. Chem. Soc. 2011, 133 (18), 7116–7120

(5) Wang, Y.; Sarkar, M.; Smith, A. E.; Krois, A. S.; Pielak, G. J. Macromolecular crowding and protein stability. J. Am. Chem. Soc. 2012, 134 (40), 16614–16618

(6) Sarkar, M.; Li, C.; Pielak, G. J. Soft interactions and crowding. Biophys. Rev. 2013, 5 (2), 187–194

(7) Danielsson, J.; Mu, X.; Lang, L.; Wang, H.; Binolfi, A.; Theillet, F.-X.; Bekei, B.; Logan, D. T.; Selenko, P.; Wennerström, H.; Oliveberg, M. Thermodynamics of protein destabilization in live cells. Proc. Natl. Acad. Sci. U.S.A. 2015, 112 (40), 12402–12407

(8) Smith, A. E.; Zhou, L. Z.; Gorensek, A. H.; Senske, M.; Pielak, G. J. In-cell thermodynamics and a new role for protein surfaces. Proc. Natl. Acad. Sci. U.S.A. 2016, 113 (7), 1725–1730

(9) Cohen, R. D.; Pielak, G. J. A cell is more than the sum of its (dilute) parts: A brief history of quinary structure. Protein Sci. 2017, 26 (3), 403–413

(10) Lobka, M.; Trylska, J. Crowder-specific modulation of hepatitis C virus NS3/4A protease activity and local structural dynamics. Protein Sci. 2026, 35 (11), e70810

(11) Dix, J. A.; Verkman, A. Crowding effects on diffusion in solutions and cells. Annu. Rev. Biophys. 2008, 37 (1), 247–263

(12) Harada, R.; Sugita, Y.; Feig, M. Protein crowding affects hydration structure and dynamics. J. Am. Chem. Soc. 2012, 134 (10), 4842

(13) Theillet, F.-X.; Binolfi, A.; Bekei, B.; Martorana, A.; Rose, H. M.; Stuiver, M.; Verzini, S.; Lorenz, D.; Van Rossum, M.; Goldfarb, D.; Selenko, P. Structural disorder of monomeric α-synuclein persists in mammalian cells. Nature 2016, 530 (7588), 45–50

(14) Speer, S. L.; Stewart, C. J.; Sapir, L.; Harries, D.; Pielak, G. J. Macromolecular crowding is more than hard-core repulsions. Annu. Rev. Biophys. 2022, 51 (1), 267–300

(15) Ito, Y.; Dötsch, V.; Masahiro, S. In-Cell NMR Spectroscopy: From Molecular Sciences to Cell Biology; New Developments in NMR, 2019. DOI: 10.1039/9781788013079

(16) Sakakibara, D.; Sasaki, A.; Ikeya, T.; Hamatsu, J.; Hanashima, T.; Mishima, M.; Yoshimasu, M.; Hayashi, N.; Mikawa, T.; Wälchli, M.; Smith, B.O.; Shirakawa, M.; Güntert, P.; Ito, Y. Protein structure determination in living cells by in-cell NMR spectroscopy. Nature 2009, 458 (7234), 102–105

(17) Ikeya, T.; Hanashima, T.; Hosoya, S.; Shimazaki, M.; Ikeda, S.; Mishima, M.; Güntert, P.; Ito, Y. Improved in-cell structure determination of proteins at near-physiological concentration. Sci. Rep. 2016, 6 (1), 38312

(18) Tanaka, T.; Ikeya, T.; Kamoshida, H.; Suemoto, Y.; Mishima, M.; Shirakawa, M.; Güntert, P.; Ito, Y. High-resolution protein 3D structure determination in living eukaryotic cells. Angew. Chem., Int. Ed. 2019, 131 (22), 7362–7366

(19) Gerez, J. A.; Prymaczok, N. C.; Kadavath, H.; Ghosh, D.; Bütikofer, M.; Fleischmann, Y.; Güntert, P.; Riek, R. Protein structure determination in human cells by in-cell NMR and a reporter system to optimize protein delivery or transexpression. *Commun*. Biol. 2022, 5 (1), 1322

(20) Feig, M.; Sugita, Y. Whole-cell models and simulations in molecular detail. Annu. Rev. Cell Dev. Biol. 2019, 35 (1), 191–211

(21) Feig, M.; Sugita, Y. Variable interactions between protein crowders and biomolecular solutes are important in understanding cellular crowding. J. Phys. Chem. B 2012, 116 (1), 599–605

(22) Heo, L.; Sugita, Y.; Feig, M. Protein assembly and crowding simulations. Curr. Opin. Struct. Biol. 2022, 73, 102340

(23) Yu, I.; Mori, T.; Ando, T.; Harada, R.; Jung, J.; Sugita, Y.; Feig, M. Biomolecular interactions modulate macromolecular structure and dynamics in atomistic model of a bacterial cytoplasm. eLife 2016, 5, e19274

(24) Singh, B.; Alvarez, G.; Gaza, J.; Rioual, E.; Sugita, Y.; Perez, A. Simulations of Protein Structure and Dynamics Beyond AlphaFold: From Structure to Function. Wiley Interdiscip. Rev. Comput. Mol. Sci. 2026, 16 (6), e70091

(25) Popielec, A.; Ostrowska, N.; Wojciechowska, M.; Feig, M.; Trylska, J. Crowded environment affects the activity and inhibition of the NS3/4A protease. Biochimie 2020, 176, 169–180

(26) Ostrowska, N.; Feig, M.; Trylska, J. Modeling crowded environment in molecular simulations. Front. Mol. Biosci. 2019, 6, 482654

(27) Ostrowska, N.; Feig, M.; Trylska, J. Varying molecular interactions explain aspects of crowder-dependent enzyme function of a viral protease. PLoS Comput. Biol. 2023, 19 (4), e1011054

(28) Lipari, G.; Szabo, A. Model-free approach to the interpretation of nuclear magnetic resonance relaxation in macromolecules. 1. Theory and range of validity. J. Am. Chem. Soc. 1982, 104 (17), 4546–4559

(29) Wozniak, S.; Feig, M. Diffusion and viscosity in mixed protein solutions. J. Phys. Chem. B 2024, 128 (47), 11676

(30) Takahashi, H.; Nakanishi, T.; Kami, K.; Arata, Y.; Shimada, I. A novel NMR method for determining the interfaces of large protein–protein complexes. Nat. Struct. Biol. 2000, 7 (3), 220–223

(31) Jung, J.; Yagi, K.; Tan, C.; Oshima, H.; Mori, T.; Yu, I.; Matsunaga, Y.; Kobayashi, C.; Ito, S.; Ugarte La Torre, D.; Sugita, Y. GENESIS 2.1: High-performance molecular dynamics software for enhanced sampling and free-energy calculations for atomistic, coarse-grained, and quantum mechanics/molecular mechanics models. J. Phys. Chem. B 2024, 128 (25), 6028–6048

(32) Martinez, L.; Shimizu, S. Molecular interpretation of preferential interactions in protein solvation: a solvent-shell perspective by means of minimum-distance distribution functions. J. Chem. Theory Comput. 2017, 13 (12), 6358–6372

(33) Martínez, L. ComplexMixtures. jl: Investigating the structure of solutions of complex-shaped molecules from a solvent-shell perspective. J. Mol. Liq. 2022, 347, 117945

