## Supplementary information for "Soft interactions in crowded intracellular environments stabilize the metastable state of proteins"

*Corresponding authors. E-mail: sugita@riken.jp and ito-yutaka@tmu.ac.jp

### Table of contents



**Materials and Methods.**

**Table S1.** NMR structure statistics for GB1 in dilute solution, in the presence of BSA and Ficoll PM70.

**Figure S1.** Chemical shift perturbation of GB1 upon the addition of BSA and Ficoll PM70.

**Figure S2.** The difference in NOE cross-peak pattern between the GB1 in dilute solution, in the presence of BSA and Ficoll PM70.

**Table S2.** Description of the simulated systems.

**Figure S3.** Dilute and crowded simulated systems.

**Figure S4.** GB1 secondary structure.

**Figure S5.** GB1 radius of gyration and Cα-RMSD for simulation initiated from a closed-core conformation.

**Figure S6.** Cα-RMSF of GB1.

**Figure S7.** GB1 radius of gyration and Cα-RMSD for simulation initiated from an open-core conformation.

**Figure S8.** GB1 conformations in dilute and 300 mg/mL Ficoll-like conditions when the simulation was initiated from an open core.

**Figure S9.** GB1 conformations in dilute and crowded conditions when the simulation was initiated from a closed core.

**Figure S10.** Metastable open-core conformation in the presence of 300 mg/mL of BSA.

**Figure S11.** SASA of GB1 over time in presence of BSA.

**Figure S12.** Cluster populations and spread for simulations initiated from an open-core conformation.

**Figure S13.** SASA of GB1 over time in dilute condition.

**Figure S14.** SASA of GB1 over time in the presence of Ficoll-like.

**Figure S15.** Ficoll-like interaction with GB1.

**Figure S16.** The number contacts between GB1 and a crowding in function of the crowder concentration.

**Figure S17.** Crowder contacts by GB1 secondary structure.

**Figure S18.** Crowder contacts by GB1 amino acid type.

**Figure S19.** Amino acid types highlighted on the GB1 structure.

### Materials and Methods

#### Preparation of stable isotope-labelled GB1 samples for in vitro NMR experiments

Uniformly $^{15}N$-labelled ($^{15}N$-), uniformly $^{13}C$ and $^{15}N$-labelled ($^{13}C/^{15}N$-), and uniformly $^{2}H$ and $^{15}N$-labelled ($^{2}H/^{15}N$-) samples were prepared for the backbone $^{15}N$-relaxation analysis, the three-dimensional structural analysis and transferred cross-saturation experiments, respectively. The purification of these GB1 samples was performed based on the procedures described previously[1] with the exception of $^{2}H/^{15}N$-GB1 for which M9 minimal medium made from 95 % $D_2O$ was used. The final GB1 fractions were concentrated and dissolved in phosphate-buffered saline (PBS) pH 7.4 (1×) (Thermo Fisher Scientific) including 0.05% $NaN_3$] including 10% $D_2O$ for NMR lock using an Amicon Ultra-15 centrifugal concentrator with 3kDa molecular size cut off (Merck).

For the preparation of $^{13}C/^{15}N$- or $^{2}H/^{15}N$-GB1 samples in the presence of BSA (Sigma-Aldrich) or Ficoll PM70 (Sigma-Aldrich), the final concentrations of GB1 and the crowder molecules were adjusted to 1 mM and 300 mg/mL, respectively, by adding the crowder molecules that had previously been dissolved in PBS.

#### Preparation of GB1 samples for in-cell NMR experiments in *E. coli* cells

JM109 (DE3) *E. coli* cells expressing $^{15}N$-labelled GB1 for in-cell NMR experiments were performed based on the procedures described previously.[1]

#### NMR spectroscopy

All in vitro NMR experiments were performed at 27 °C on a Bruker Avance-III HD 600 MHz spectrometer equipped with a cryogenic triple-resonance probehead.

All 2D NMR spectra were processed using the Azara 2.8 software suite (Wayne Boucher and Department of Biochemistry, The University of Cambridge). For all 3D NMR data, a non-uniform sampling scheme was used for the indirectly observed dimensions to reduce experimental time. Either quantitative maximum entropy (QME)[2] or compressive sensing with CambridgeCS software (Mark J. Bostock, Robert Tovey and Daniel Nietlispach, Department of Biochemistry, The University of Cambridge)[3] was used for processing the non-uniformly sampled dimensions. All spectra were visualised and analysed using the CcpNmr Analysis 2.5.2 software.[4]

For the structure analysis, 2D $^{1}H$-$^{15}N$ HSQC, 2D $^{1}H$-$^{13}C$ constant-time HSQC, 3D $^{15}N$-separated and 3D $^{13}C$-separated NOESY-HSQC spectra with a mixing time of 100 ms were measured and analysed for the collection of NOE-derived distance restraints. The NMR resonances for GB1 in the presence of BSA or Ficoll PM70 were assigned completely by transferring the assignments in dilute solution, since the chemical shift differences caused by the addition of these crowders were small.

The longitudinal ($T_1$) and the transverse ($T_2$) relaxation rates of backbone $^{15}N$ nuclei were measured in a pseudo-3D manner. 8 relaxation delays in the range of 15–1005 ms and 6 delays between 14–110 ms were used for the $T_1$ and $T_2$ experiments, respectively.

Transferred cross-saturation experiments were performed using essentially identical procedures described in Takahashi et al.[5] The saturation of $^{1}H$ resonances of BSA and Ficoll PM70 was achieved by a band-selective adiabatic saturation scheme with the carrier frequencies of 1 ppm and 2.5 ppm, respectively. The intensity reduction ratio $[(I_{ref} - I_{sat})/I_{ref}]$ of backbone $^{1}H^{N}$-$^{15}N$ correlation cross peaks of GB1 in the presence of BSA (300 mg/mL) or Ficoll PM70 were calculated, where $I_{ref}$ and $I_{sat}$ represent the peak intensities observed without and with irradiation, respectively.

#### Structure calculation.

The solution structures of GB1 on its own, in the presence of BSA and Ficoll PM70 were calculated with the program CYANA[6] version 3.9.9 using automated NOE assignment and torsion angle dynamics, which was started from 100 conformers with random torsion angle values. The CYANA simulated annealing schedule was applied with 50,000 torsion angle dynamics steps. In addition of the NOE-derived distance restraints, backbone torsion angle restraints obtained from the chemical shifts by utilising TALOS-N server[7] were added to the input for CYANA. The 20 conformers with the lowest final CYANA target function values were refined by using Amber version 22[8] with ff19SBonlysc force field[9] and OPC water model[10] in the presence of the experimental restraints.

#### Preparation of solute structures

For GB1, three models were randomly chosen in the CYANA output bundle of 20 structures calculated in dilute condition and with BSA crowders. We will refer to open-core conformation for the structure calculated in the presence of BSA and closed-core for the one calculated in dilute condition. GB1 was prepared using CHARMM-GUI servers.[11] The net charge at pH 7.4 is 4e- and a total of 862 atoms.

The structure PDB ID 4F5S[12] was used to model BSA in the MD simulations. The protein was prepared using CHARMM-GUI servers.[11] Residues were assigned standard protonation states at pH 7.4, with histidine residues 3, 9, 18, 39, 59, 67, 105, 145, 241, 246, 287, 337, 366, 378, 463, 509 and 534 as HSD. The net charge at pH 7.4 is 17e- and a total of 9219 atoms.

As Ficoll used for NMR experiments is a large 70 kDa molecule and its highly branched structure is not known and diverse, in MD Ficoll was modelled using blocks of tetra sucroses. This approach was previously found to mimic Ficoll conditions in MD simulations.[13] We will refer to it as Ficoll in this publication. The force field parameters for tetra sucrose were taken from.[13]

#### Preparation of simulation system

Three types of systems were built: GB1 in dilute conditions, GB1 in BSA, and GB1 with Ficoll (Table S2). The system in dilute conditions was built using VMD[14] whereas the systems with BSA or Ficoll crowders were built using CHARMM-GUI.[11, 15] Crowder concentrations ranged from 100 to 300 mg/mL to match the experimental concentrations. All simulations were performed with explicit TIP3P water molecules[16, 17] and the CHARMM36m force field.[18] $K^+$ and $Cl^-$ ions were added to neutralize the system and reach an ionic strength of 150 mM. Representative initial configurations of each condition are shown in Figure S3.

#### Molecular dynamics simulations

First, all systems listed in Supplementary Table S1 were energy-minimized for 20,000 steps using the steepest descent algorithm. Energy minimization was followed by a multi-stage thermalization. For crowded systems, the temperature was gradually increased to 300 K in five stages. The first four stages consisted of 4,000 steps each at 50 K, 100 K, 200 K, and 250 K, respectively. The fifth stage was performed at 300 K for 10,000 steps. These thermalization stages were performed in the NVT ensemble with a 2 fs time step. The systems were subsequently equilibrated in the NPT ensemble for 125,000 steps also using a 2 fs time step. The final equilibration was performed at 300 K and 1 atm using the VRES integrator and hydrogen mass repartitioning (HMR) on the solute (HMR ratio = 3.0, X–H ratio = 2.0), with thermostat and barostat coupling periods of 10 steps,[19] allowing for 3.5 fs time step.

For the system in dilute conditions, three 300 K and 1 atm equilibration stages were reformed. The first two stages consisted of 25,000 steps each in the NVT ensemble, followed by 50,000 in the NPT ensemble with a 2 fs time step. The final equilibration stage was performed for 25,000 steps using the VRES integrator with a 3.5 fs with HMR.

During all equilibration stages, harmonic positional restraints of 1 kcal $mol^{-1}$ $Å^{-2}$ were applied to the solute (BSA, GB1, and Ficoll). Production simulations for each system were run for 1050 ns using GENESIS versions 2.1.5 or 2.1.6.[20] Simulations were performed at 300 K and 1 atm using the Bussi thermostat. To ensure a realistic description of the crowded systems, interactions between the solute and explicit water molecules were increased by a factor of 1.03.[21]

#### Trajectory analysis

For each trajectory, 1000 frames were analysed using GENESIS scripts together with the MDAnalysis and MDTraj Python libraries.[20, 22-24] The Cα-root-mean-square deviation (RMSD), Cα-root-mean-square fluctuation (RMSF), radius of gyration ($R_G$), and secondary structures were calculated. RMSD and RMSF values were calculated after structural superposition onto the Cα atoms of residues 24–38 (helix) of the initial structure. Secondary structure was assigned using the DSSP algorithm in MDAnalysis.[23, 24] Structural figures were prepared using ChimeraX.[25-27]

Representative conformations of GB1 were identified by k-means clustering using GENESIS.[20] Structures were superposed onto the Cα atoms of residues 24–38 (helix), and clustering was performed using the Cα atoms. The analysis employed 10 clusters, 10 iterations to calculate the average coordinates, a maximum of 100 k-means iterations, and a convergence threshold of 98%.

Center-of-mass (COM) distances along the trajectories were computed using GENESIS,[20] whereas distances in representative structures or cluster centroids were calculated using MDAnalysis.[23, 24] Loop opening was quantified by measuring the COM distances between the backbone atoms of residues 24–28 (top of the helix) and 48–51 (loop 4, L4). For comparison with experimentally derived NOE restraints, COM distances were also calculated between residues 4 and 51, 24 and 46, and 4 and 46.

The solvent-accessible surface area (SASA) of GB1 was calculated with MDTraj using the Shrake–Rupley algorithm in residue mode with a probe radius of 1.4 Å for GB1.[22] Protein–crowder contacts were calculated using MDAnalysis[23, 24] with distance cutoffs of 6.0 Å.[25-28] Coordination numbers were computed using ComplexMixtures.jl.[29, 30] For each crowded condition at 300 mg/mL, the solute was defined as two GB1s and solvent was defined by the crowders (7 BSA or 295 Ficoll molecules).

**Table S1.** NMR structure statistics for GB1 in dilute solution, in the presence of BSA and Ficoll PM70.

| Quantity [1] | in dilute solution | + BSA | + Ficoll PM70 |
| --- | --- | --- | --- |
| Assigned $^{1}H/^{13}C/^{15}N$ chemical shifts | 238/178/61 | 212/177/60 | 216/178/61 |
| NOE distance restraints [2] | 497/237/473 | 374/208/382 | 631/316/673 |
| Dihedral angle restraints ($\phi/\psi$) | 104 | 104 | 104 |
| Max. distance restraint violation (Å) | 0.36 ± 0.15 | 0.73 ± 0.21 | 0.39 ± 0.08 |
| Max. dihedral angle restraint violation (º) | 40.2 ± 18.8 | 49.1 ± 17.3 | 32.8 ± 8.9 |
| Deviations from idealized geometry: | | | |
| Bond lengths (Å) | 0.0188±0.0246 | 0.0188±0.0248 | 0.0186±0.0242 |
| Bond angles (º) | 3.14 ± 3.97 | 3.24 ± 4.15 | 2.98 ± 3.83 |
| AMBER energy (kcal/mol) | –5,997 ± 318 | –6,044 ± 333 | –6,466 ± 226 |
| AMBER vdW energy (kcal/mol) | –700 ± 42 | –683 ± 44 | –713 ± 32 |
| Ramachandran plot statistics [3] (%) | 92/8/0/0 | 85/15/0/0 | 90/10/0/0 |
| Backbone RMSD (Å) | 0.55 ± 0.06 | 0.83 ± 0.19 | 0.41 ± 0.07 |
| All heavy atom RMSD (Å) | 0.89 ± 0.08 | 1.18 ± 0.18 | 0.75 ± 0.06 |
| Backbone RMSD to that in dilute solution (Å) [4] | – | 1.35 | 0.64 |
| All heavy atom RMSD to that in dilute solution (Å) [4] | – | 1.90 | 1.03 |

[1] Where applicable, the average value and the standard deviation over the 20 energy-refined conformers with the lowest energy or highest posterior metric are given.

[2] Short/medium/long-range distance restraints derived from NOESY spectra.

[3] Percentage of residues in the most favoured/additionally allowed/generously allowed/disallowed regions of the Ramachandran plot according to the program PROCHECK.

[4] RMSD between the mean structure of the ensemble and the mean structure in dilute solution.

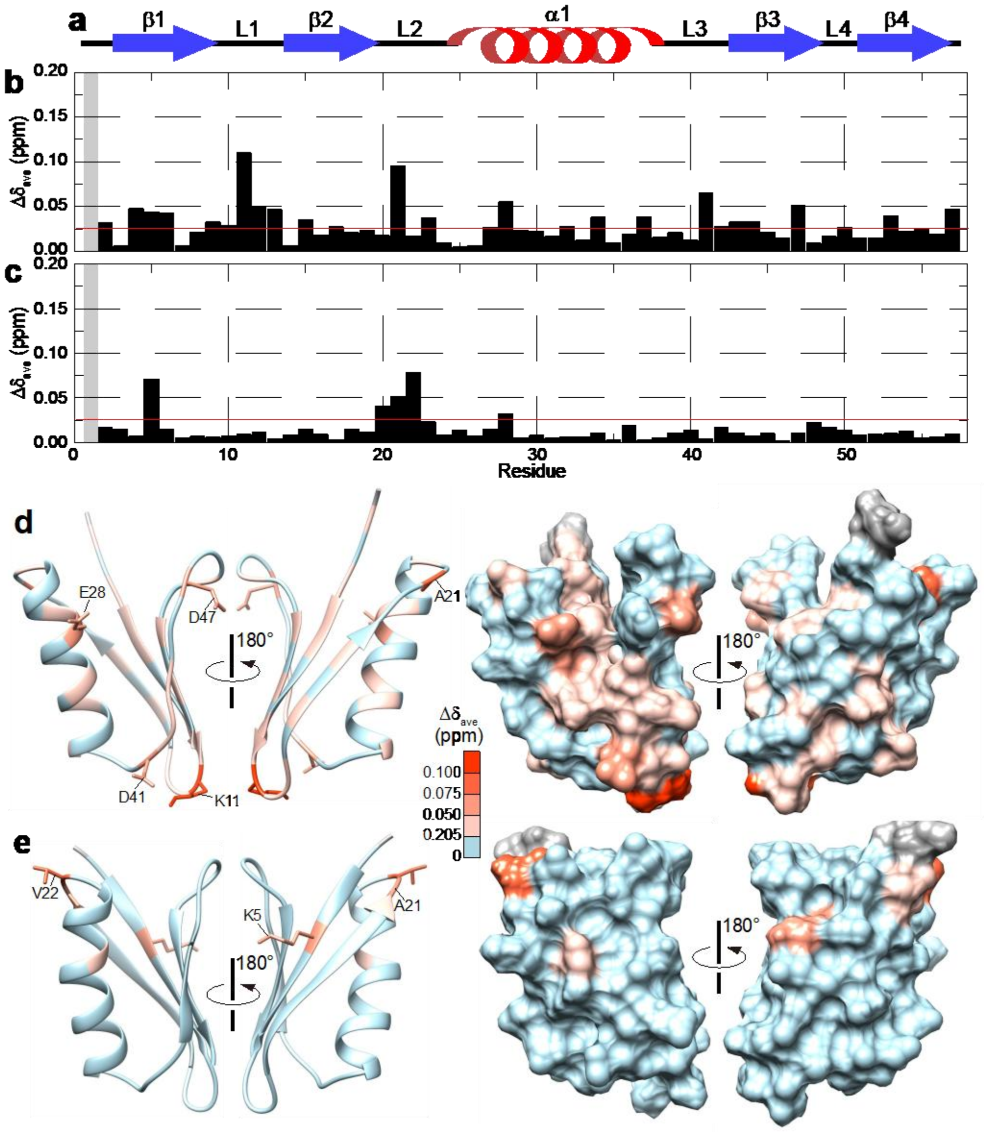


**Figure S1.** Chemical shift perturbation of GB1 upon the addition of BSA and Ficoll PM70. The chemical shift differences of backbone $^1H^N$ and $^{15}N$ nuclei between the GB1 in dilute solution and in the presence of BSA (300 mg/mL) (**a**) the secondary structure of GB1. (**b**) or in the presence of Ficoll PM70 (**c**). The mean shift difference $\Delta\delta_{ave}$ was calculated as $[(\Delta\delta^1H^N)^2 + (\Delta\delta^{15}N/5)^2]^{1/2}$ where $\Delta\delta^1H^N$ and $\Delta\delta^{15}N$ are the chemical shift differences (ppm). The N-terminal methionine residue for which $^1H$-$^{15}N$ correlation cross peak was not observed is shown in grey. The chemical shift perturbations upon the addition of BSA (**d**) or Ficoll PM70 (**e**) are exhibited on the ribbon diagrams (left panels) or the surfaces (right panels) of corresponding GB1 structures. The residues showing chemical shift perturbations are coloured as follows: light blue ($\Delta\delta_{ave} < 0.025$ ppm); pale red ($0.025$ ppm $\leq \Delta\delta_{ave} < 0.05$ ppm); light orange ($0.05$ ppm $\leq \Delta\delta_{ave} < 0.075$ ppm); orange ($0.075$ ppm $\leq \Delta\delta_{ave} < 0.1$ ppm); red ($\Delta\delta_{ave} \geq 0.1$ ppm).

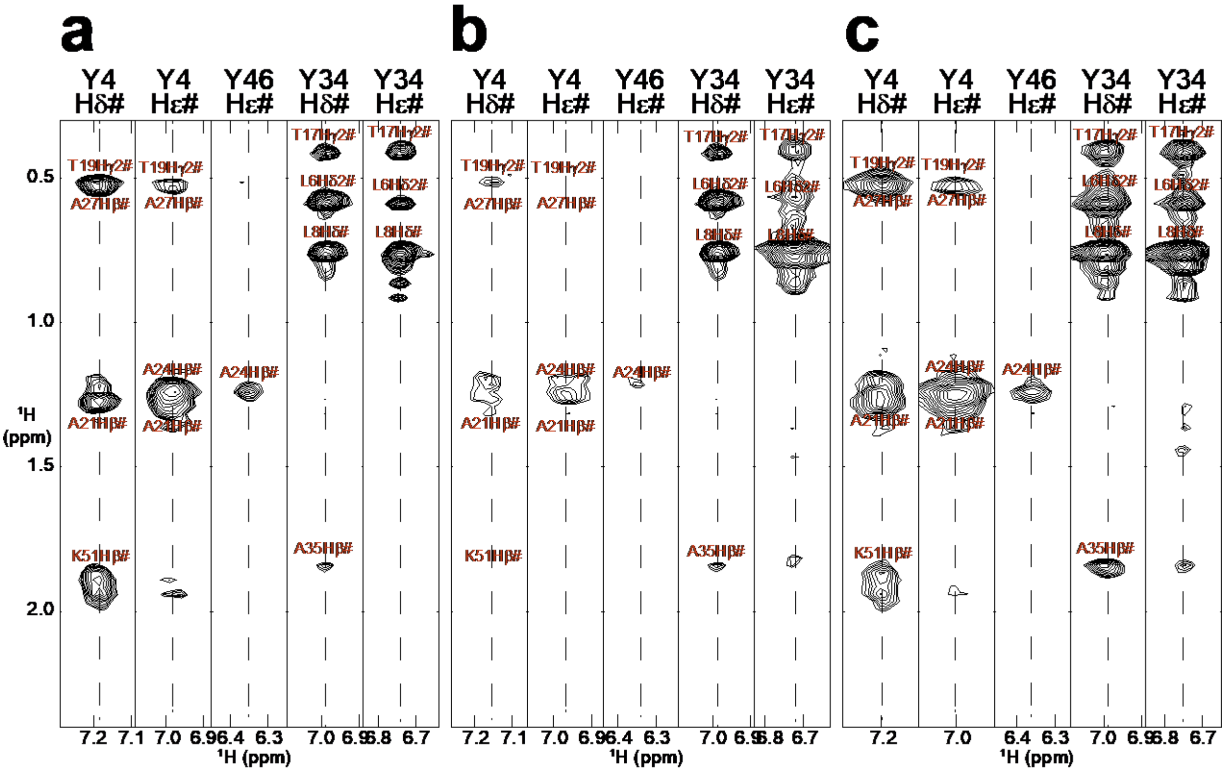


**Figure S2.** The difference in NOE cross-peak pattern between the GB1 in dilute solution, in the presence of BSA and Ficoll PM70. The examples of NOEs observed between the β-sheet and α-helix are shown in the $^1H$-$^1H$ cross-sections corresponding to the $^{13}C$ chemical shifts of $C^δ$ and $C^ε$ carbons of Y4, and $C^ε$ carbons of Y46 extracted from the $^{13}C$-separated NOESY spectra of GB1 in dilute solution (**a**), in the presence of BSA (300 mg/mL) (**b**), and in the presence of Ficoll PM70 (300 mg/mL) (**c**). For comparison, $^1H$-$^1H$ cross-sections corresponding to the $^{13}C$ chemical shifts of $C^δ$ and $C^ε$ carbons of Y34, which is located at the C-terminal end of the helix, are also shown. The NOE cross peaks which were assigned through the CYANA calculations are annotated in red.

**Table S2.** Description of the simulated systems.

| System | Replica | NBFIX | Atoms[1] | BSA | Ficoll | GB1 | GB1 conf.[2] | $H_2O$[3] | $K^+$ | $Cl^-$ | Box ($Å^3$)[4] |
|---|---|---|---|---|---|---|---|---|---|---|---|
| Dilute | 3 | + | 24 564 | – | – | 1 | Open | 7 890 | 26 | 22 | 64 |
| B100 | 1 | + | 237 384 | 3 | – | 2 | Open | 69 187 | 250 | 191 | 136 |
| B200 | 1 | + | 235 767 | 5 | – | 2 | Open | 62 506 | 262 | 169 | 136 |
| B300 | 1 | + | 234 137 | 7 | – | 2 | Open | 55 820 | 274 | 147 | 136 |
| F100 | 3 | + | 234 895 | – | 99 | 2 | Open | 70 860 | 202[5] | 194[5] | 136 |
| F200 | 3 | + | 230 534 | – | 197 | 2 | Open | 62 763 | 171 | 163 | 136 |
| F300 | 3 | + | 226 479 | – | 295 | 2 | Open | 55 154 | 142 | 134 | 136 |
| Dilute | 3 | + | 24 550 | – | – | 1 | Closed | 7 880 | 26 | 22 | 64 |
| B100 | 1 | + | 237 282 | 3 | – | 2 | Closed | 69 153 | 250 | 191 | 136 |
| B200 | 1 | + | 235 713 | 5 | – | 2 | Closed | 62 488 | 262 | 169 | 136 |
| B300 | 1 | + | 234 201 | 7 | – | 2 | Closed | 55 841 | 274 | 147 | 136 |
| F100 | 3 | + | 235 083 | – | 99 | 2 | Closed | 70 922 | 202 | 194 | 136 |
| F200 | 3 | + | 230 620 | – | 197 | 2 | Closed | 62 791 | 171 | 163 | 136 |
| F300 | 3 | + | 226 680 | – | 295 | 2 | Closed | 54 834 | 142 | 134 | 136 |

[1] Average number of atoms in the replicas.
[2] GB1 starting conformation.
[3] Average number of water molecules in the replicas.
[4] Size of the simulation box.
[5] One system with 201 $K^+$ and 193 $Cl^-$.

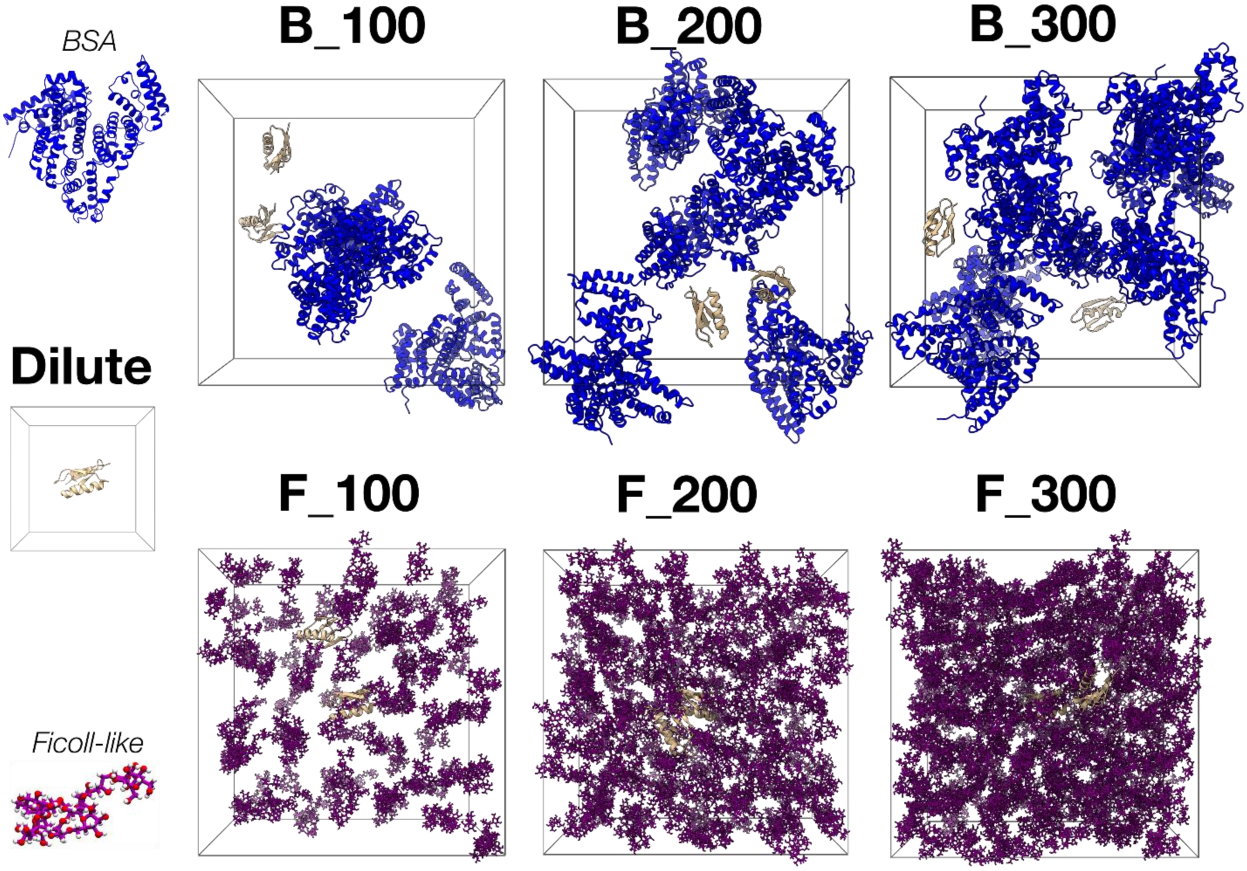


**Figure S3.** Dilute and crowded simulated systems. Starting configuration for all-atom molecular dynamics simulations in explicit solvent. For clarity water molecules and ions are not shown. Left, dilute system. Right, crowded systems with increasing crowder concentrations from left to right (100 to 300 mg/mL). Each system has two copies of GB1 (in sand color). BSA are represented in blue and Ficoll-like crowders are represented in purple.

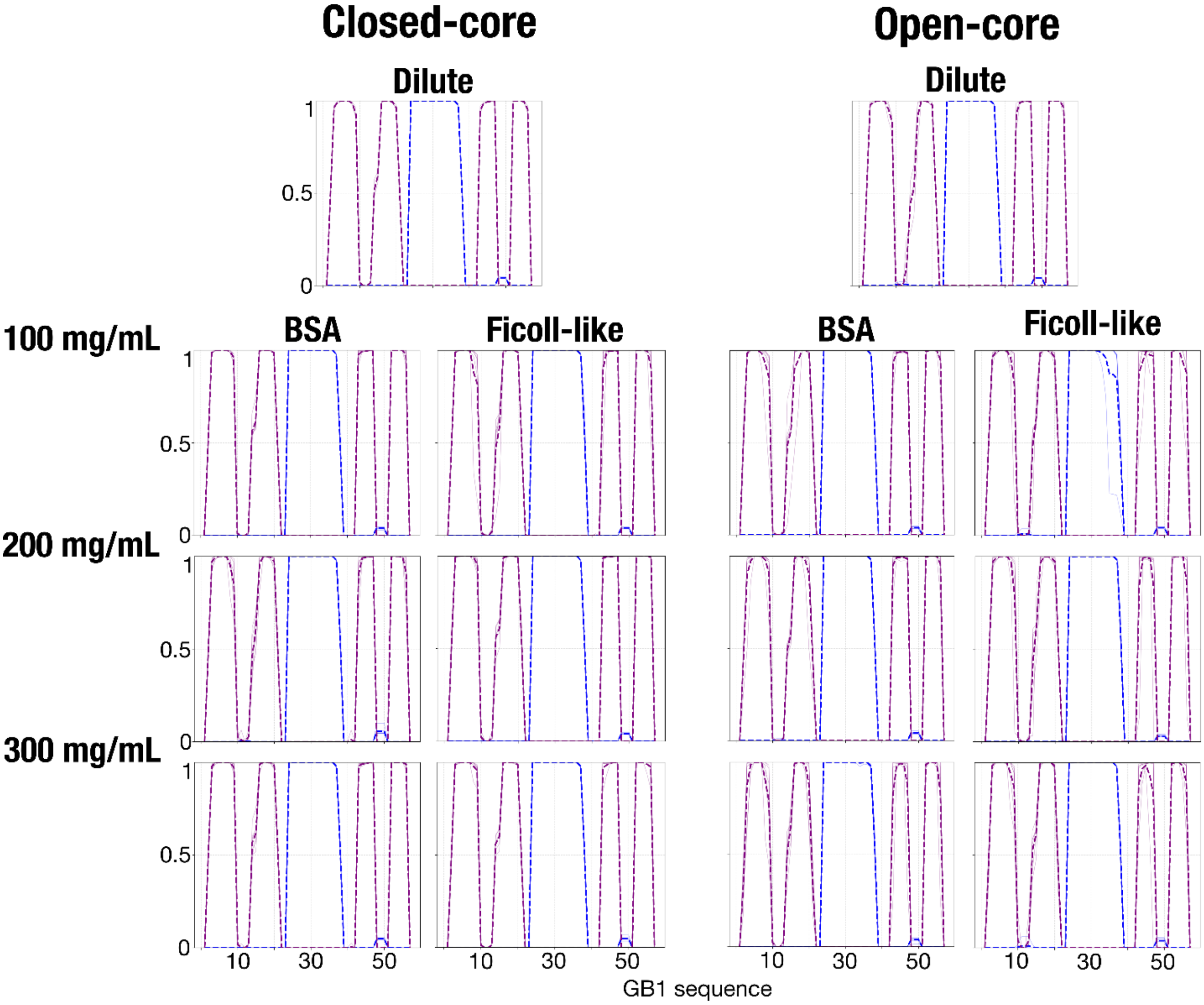



**Figure S4.** GB1 secondary structure. Helical conformations are shown in blue and β-sheet conformations in purple. Each plot includes data for all GB1 molecules simulated under the corresponding condition. Dashed lines indicate the mean.

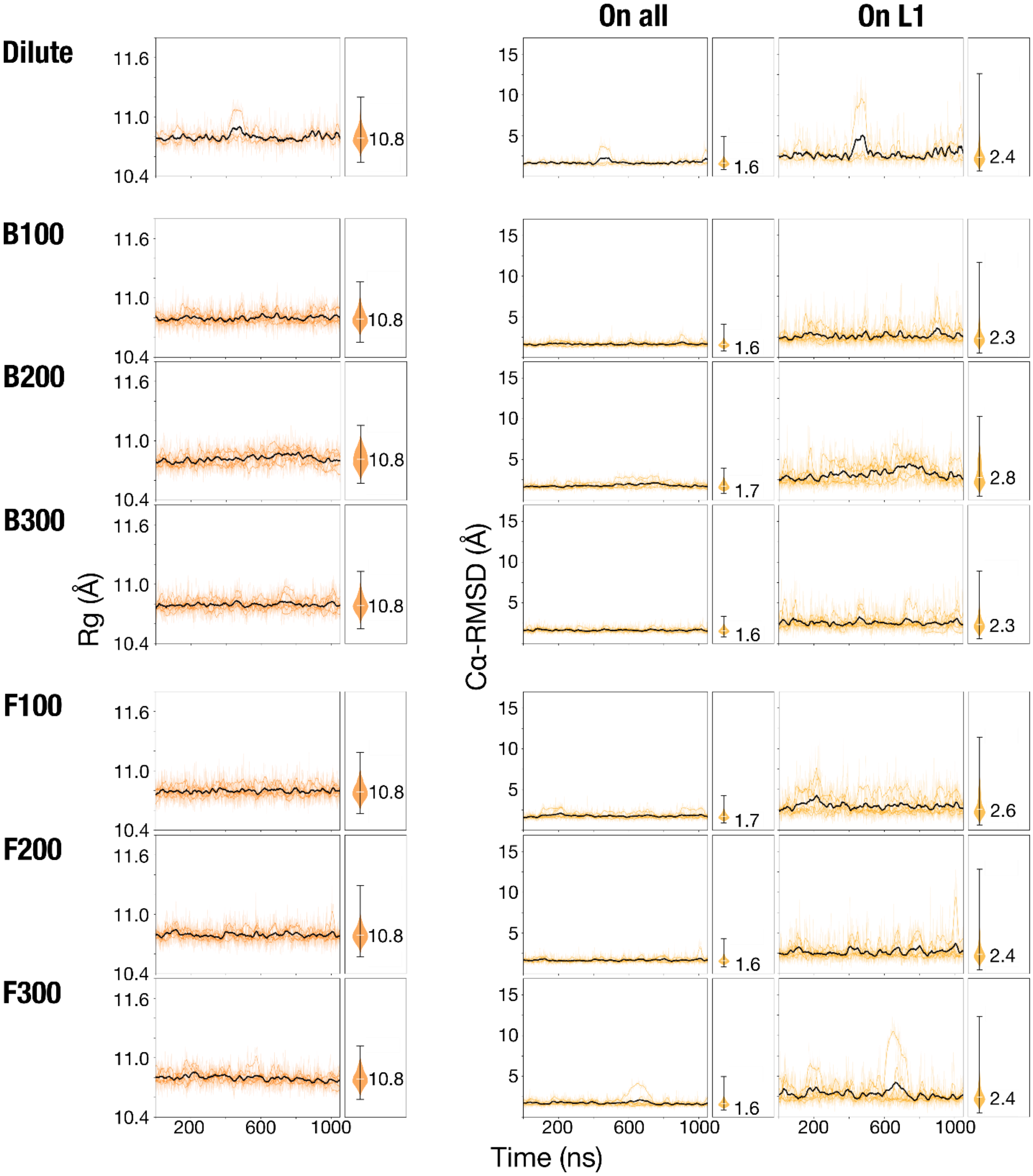


**Figure S5.** GB1 radius of gyration and Cα-RMSD for simulation initiated from a closed-core conformation Left, radius of gyration. Right, Cα-RMSD on all and only on L1. Each plot includes data for all GB1 molecules simulated under the corresponding condition. Black lines indicate the mean. Violin plots illustrate the data dispersion.

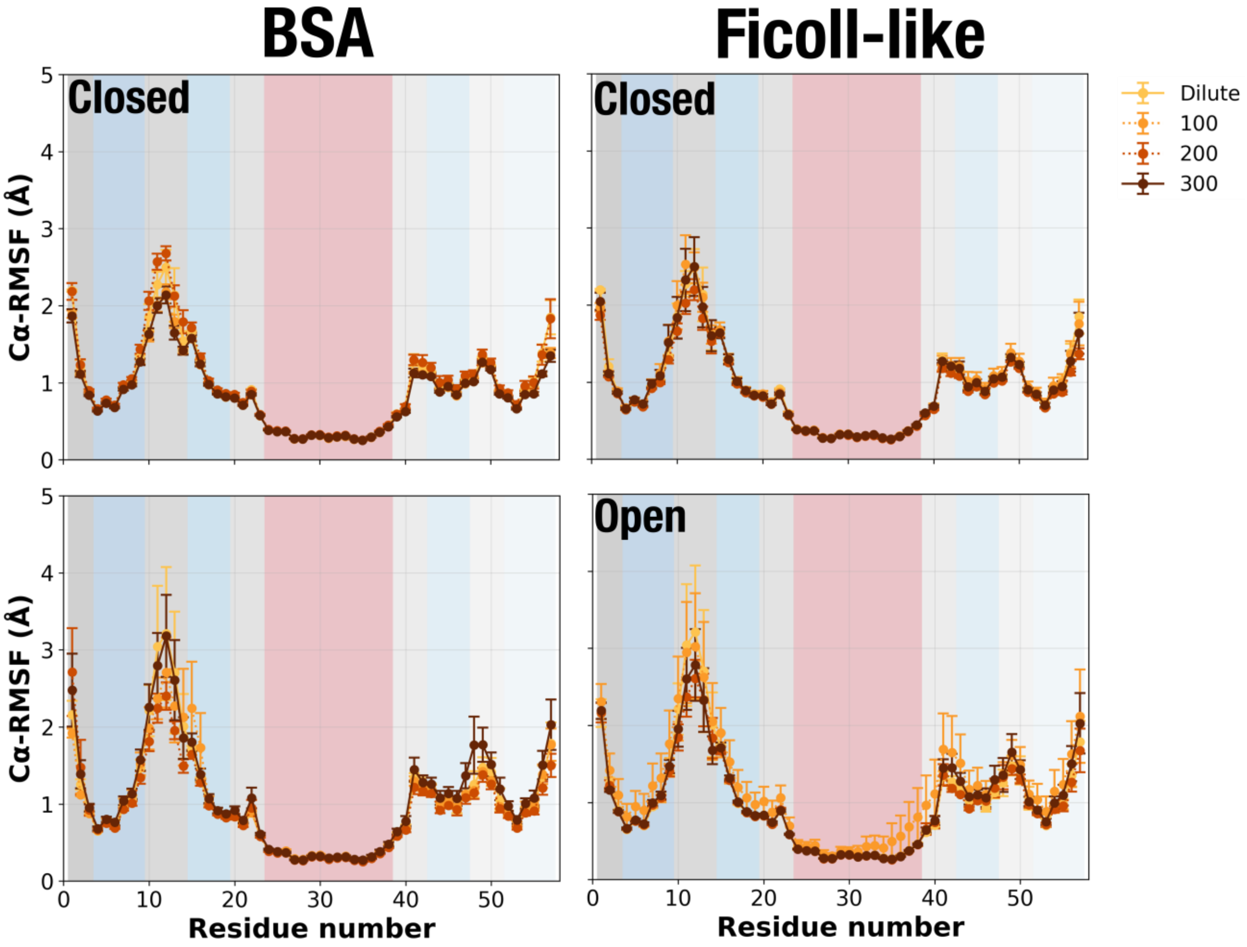


**Figure S6** Cα-RMSF of GB1. The Cα-RMSF of the GB1 for simulation initiated from a closed-core conformation (top) and open-core conformation (bottom). The standard error of the mean (SEM) is displayed.

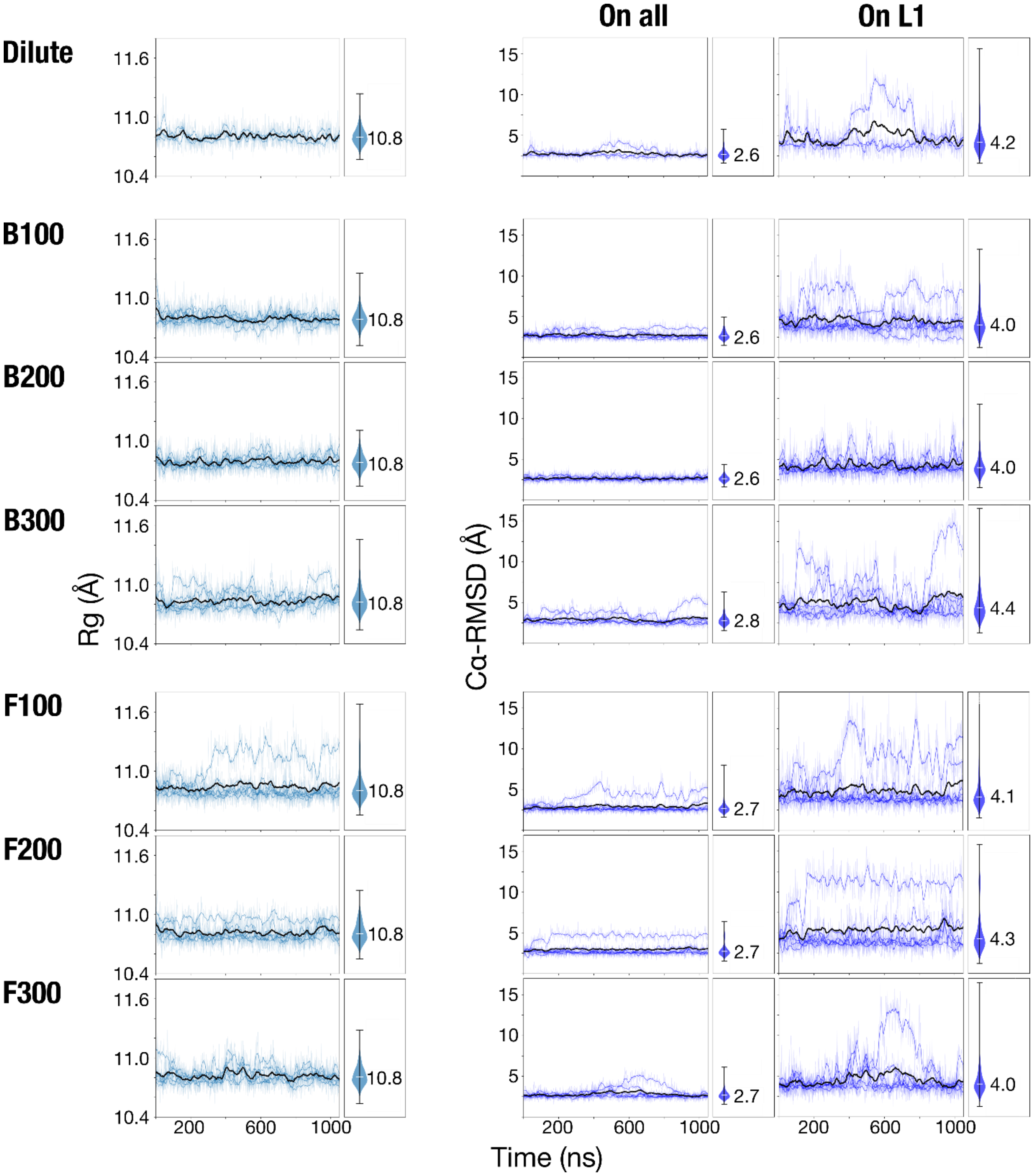


**Figure S7.** GB1 radius of gyration and Cα-RMSD for simulation initiated from an open-core conformation. Right, Cα-RMSD on all and only on L1. Each plot includes data for all GB1 molecules simulated under the corresponding condition. Black lines indicate the mean. Violin plots illustrate the data dispersion.

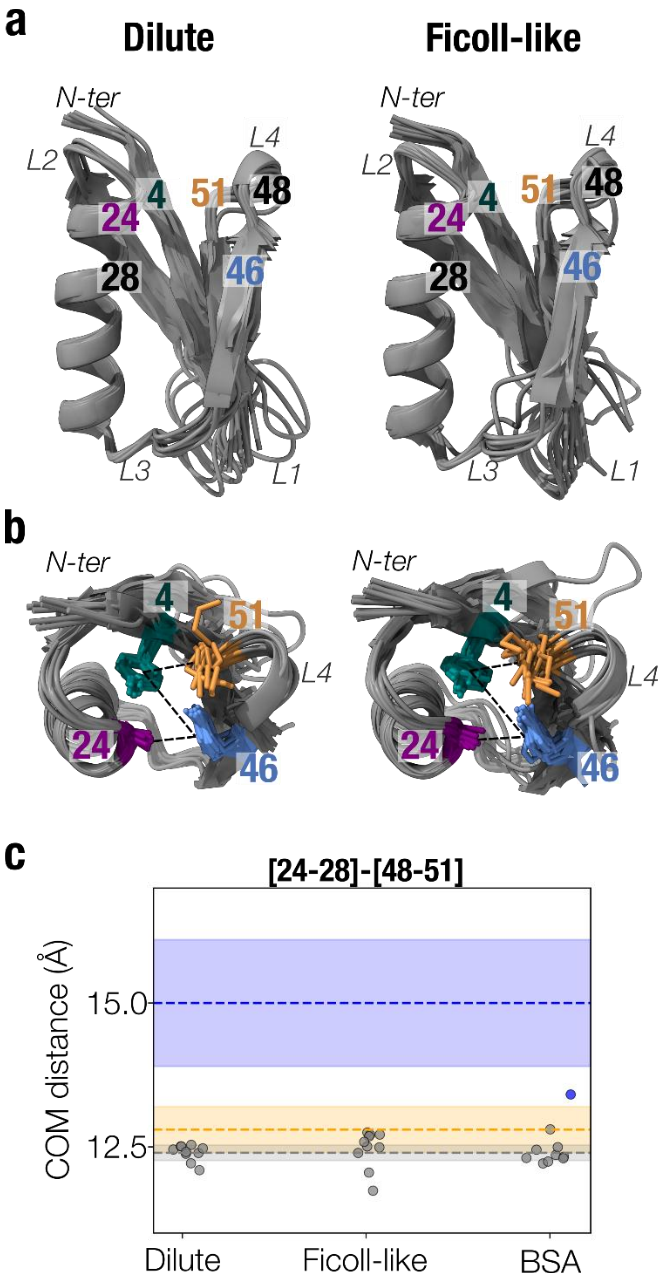


**Figure S8.** GB1 conformations in dilute and 300 mg/mL Ficoll-like conditions when the simulation was initiated from an open core. (**a**) Representative GB1 structures from all-atom MD simulations (k-means clustering, $n = 10$) in dilute solution and in 300 mg/mL Ficoll-like superposed on the helix Cα atoms of centroid 1. (**b**) Structures from (**a**) rotated 80°, highlighting residues 4, 51, 24, and 46 (teal, orange, purple, light blue). Black dashed lines: NOE-derived distances (Y4–K51, Y4–Y46, A24–Y46). (**c**) Center-of-mass (COM) distance between segments 24–28 and 48–51 for individual conformations (grey dots); grey dashed line: mean ± SD for conformations visited under dilute conditions during all-atom MD simulations. Dashed lines with shaded regions show mean ± SD from NMR-derived ensembles (BSA, blue; dilute, orange).

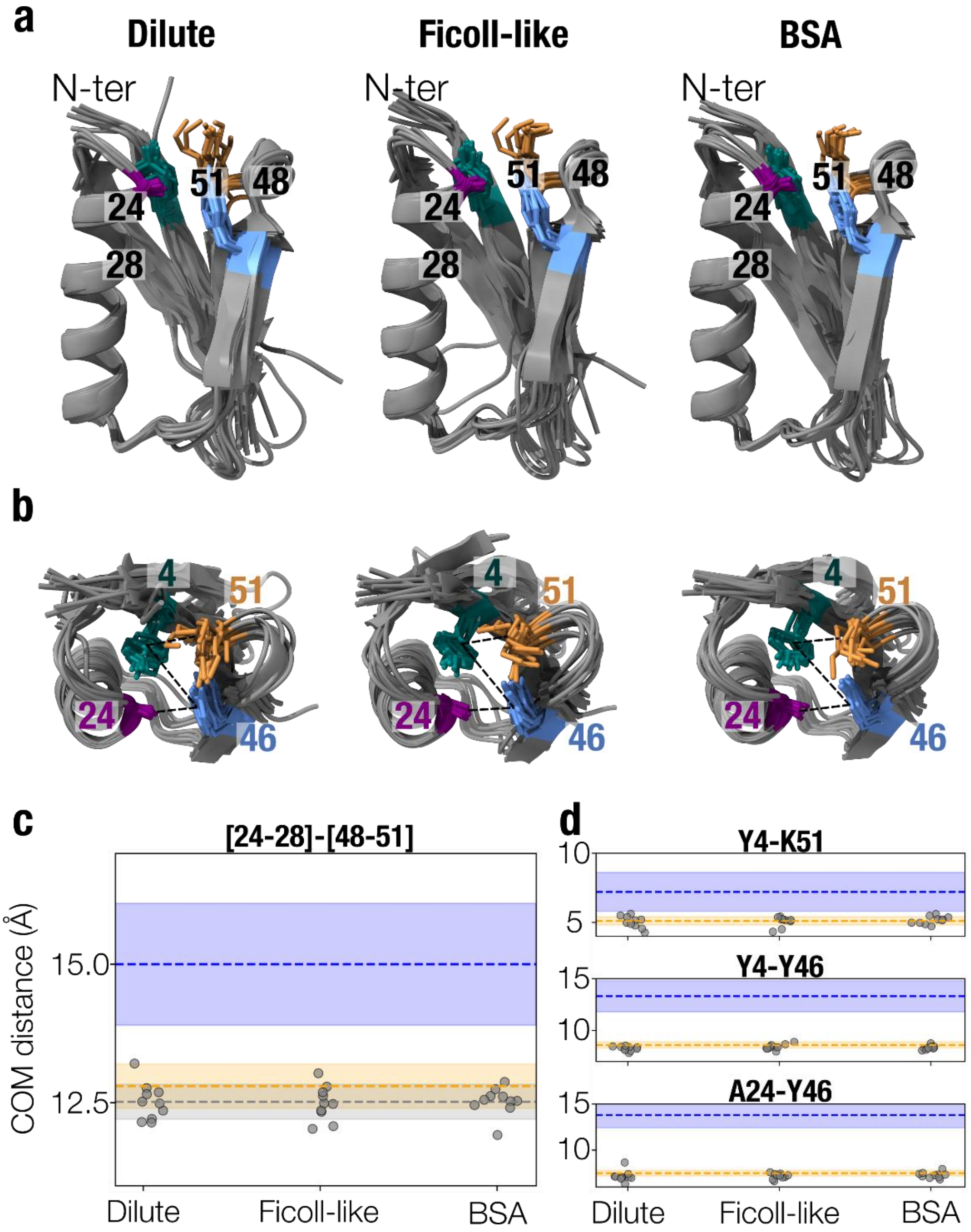


**Figure S9.** GB1 conformations in dilute and crowded conditions when the simulation was initiated from a closed core. (**a**) Representative GB1 structures from all-atom MD simulations (k-means clustering, $n = 10$) in dilute solution and in 300 mg/mL Ficoll-like or BSA crowder, superposed on the helix Cα atoms of centroid 1. (**b**) Structures from (**a**) rotated 80°, highlighting residues 4, 51, 24, and 46 (teal, orange, purple, light blue). Black dashed lines: NOE-derived distances (Y4–K51, Y4–Y46, A24–Y46). (**c**) Center-of-mass (COM) distance between segments 24–28 and 48–51 for individual conformations (grey dots); grey dashed line: mean ± SD for conformations visited under dilute conditions during all-atom MD simulations. (d) COM distances corresponding to the NOE-derived distances in (**b**). In (**c,d**), dashed lines with shaded regions show mean ± SD from NMR-derived ensembles (BSA, blue; dilute, orange).

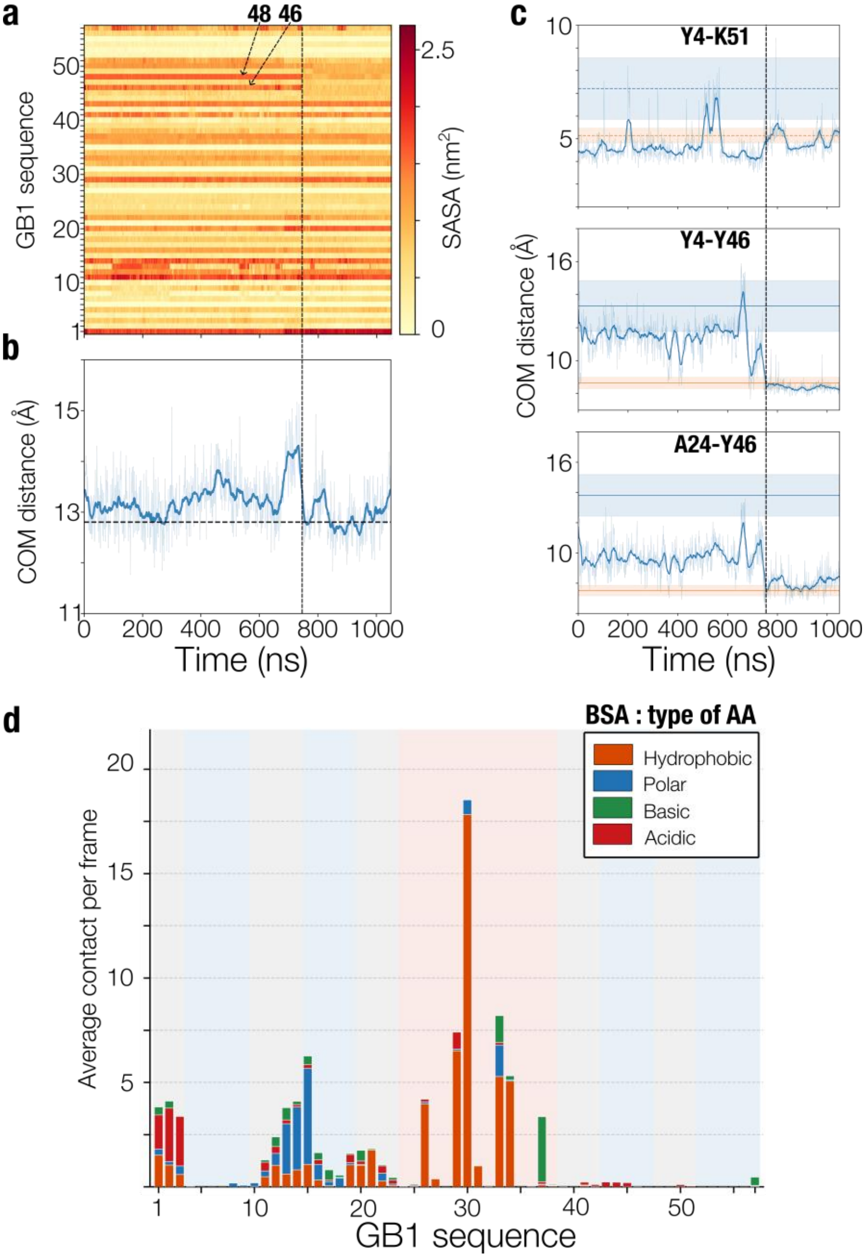


**Figure S10.** Metastable open-core conformation in the presence of 300 mg/mL of BSA. (**a**) SASA values calculated along the simulations, (**b**) COM distance in between the segment 24-28 (top of the helix) and 48-51 (L4) and (**c**) COM distance in between Y4-K51, Y4-Y46, and A24-Y46. (**d**) Total contacts per GB1 residue during the first ~ 800 ns of simulation according to the amino-acid type of BSA.

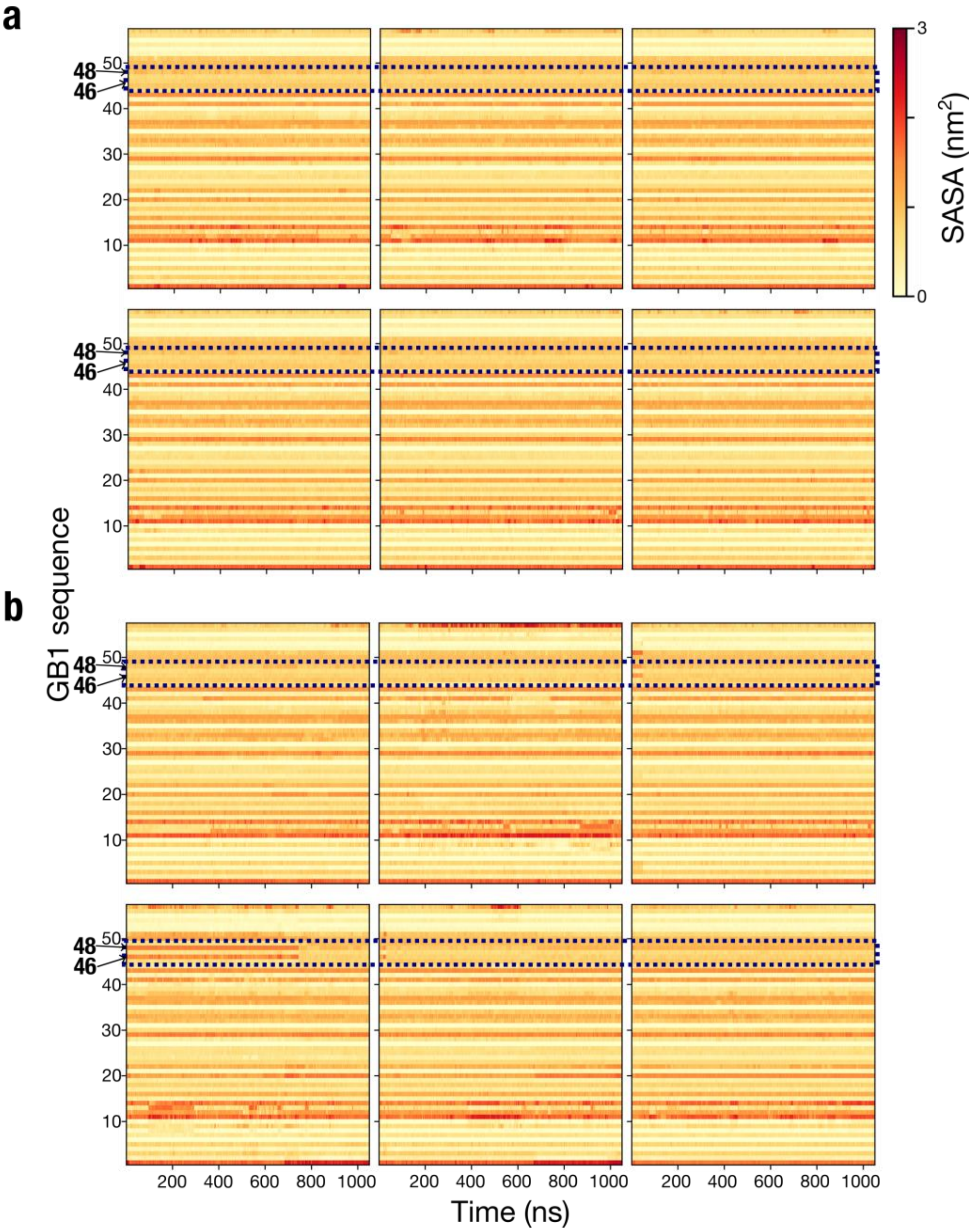


**Figure S11.** SASA of GB1 over time in presence of BSA. SASA values calculated over the course of the simulations initiated from (**a**) a closed- and (**b**) an open-core conformation in presence of 300 mg/mL of BSA.

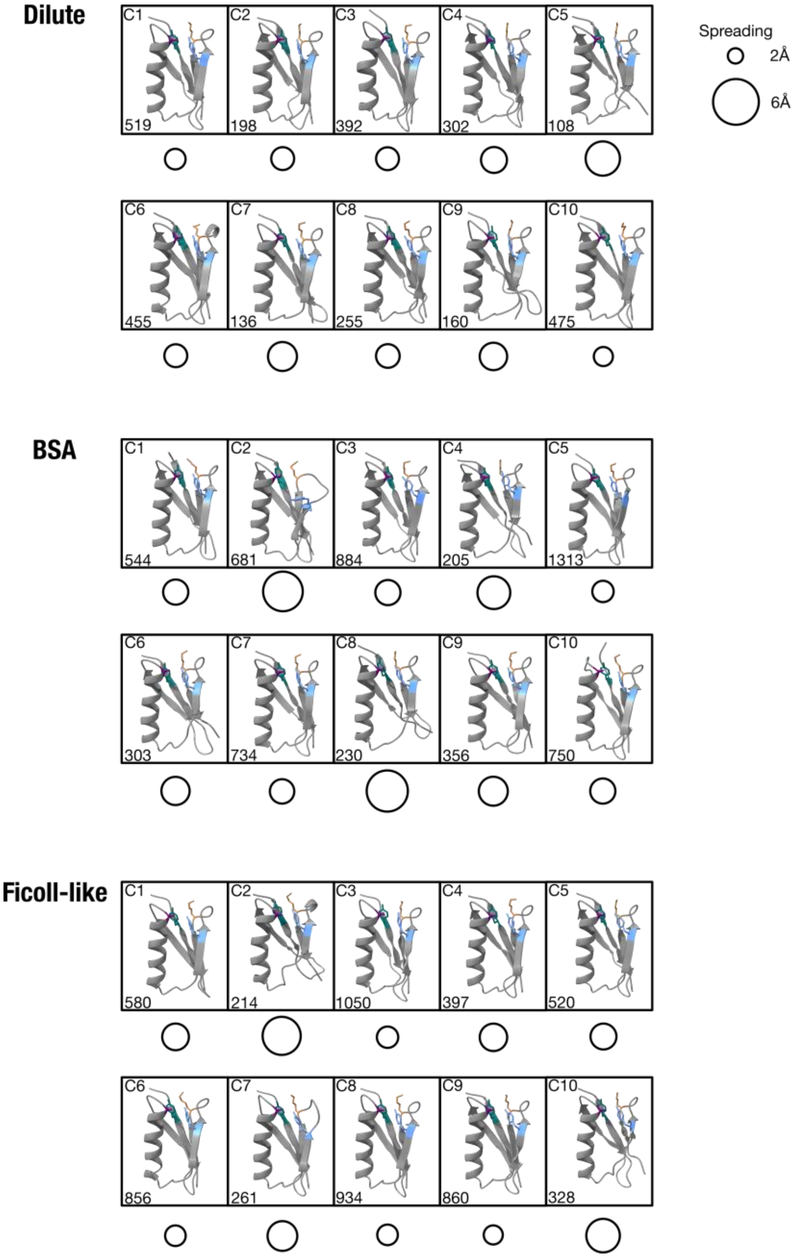


**Figure S12.** Cluster populations and spread for simulations initiated from an open-core conformation. The corresponding cluster number is indicated in the upper left corner of each panel. The number of frames is indicated in the lower left corner. The spread of each cluster is represented by a circle below each panel.

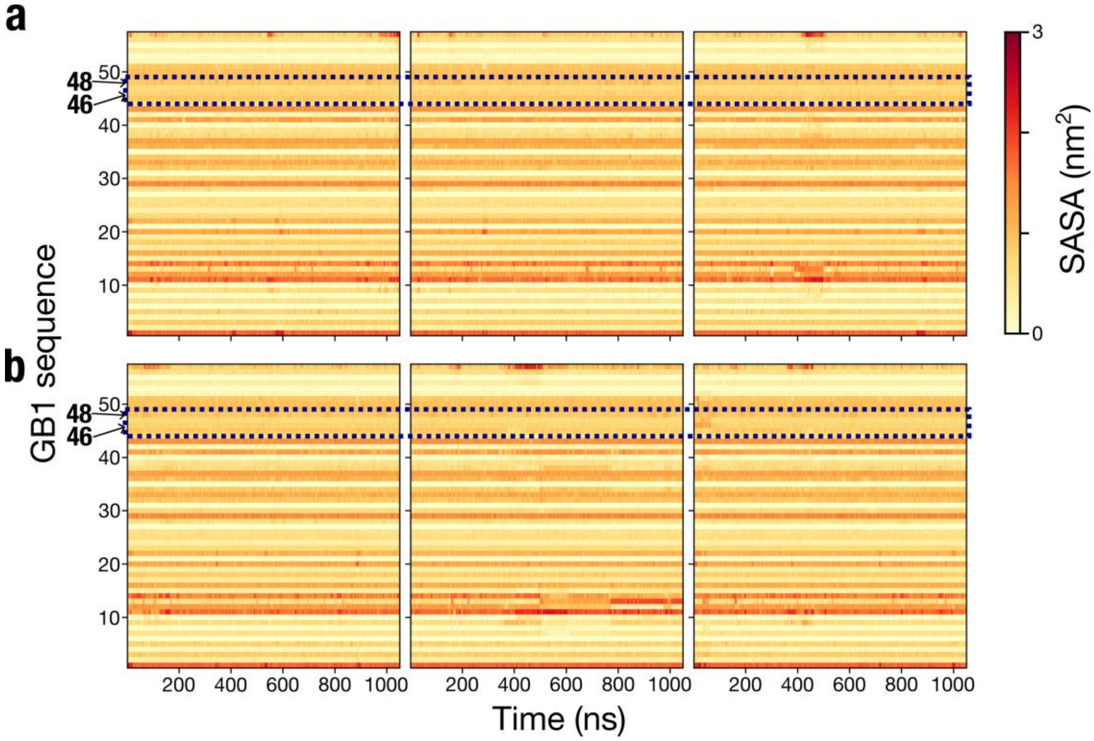


**Figure S13.** SASA of GB1 over time in dilute condition. SASA values calculated over the course of the simulations initiated from (**a**) a closed- and (**b**) an open-core conformation under dilute.

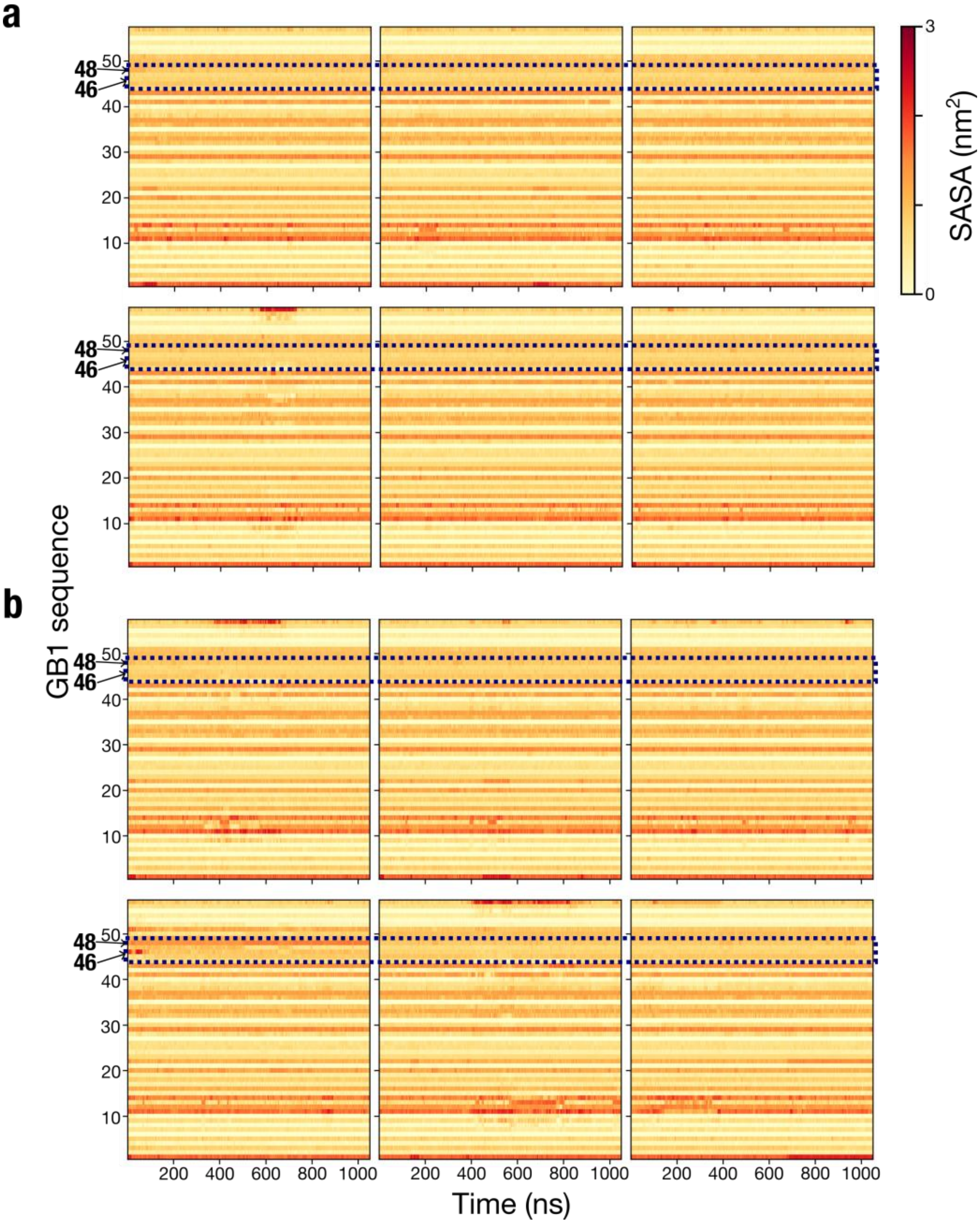


**Figure S14.** SASA of GB1 over time in the presence of Ficoll-like. SASA values calculated over the course of the simulations initiated from (**a**) a closed- and (**b**) an open-core conformation in presence of 300 mg/mL of Ficoll-like.

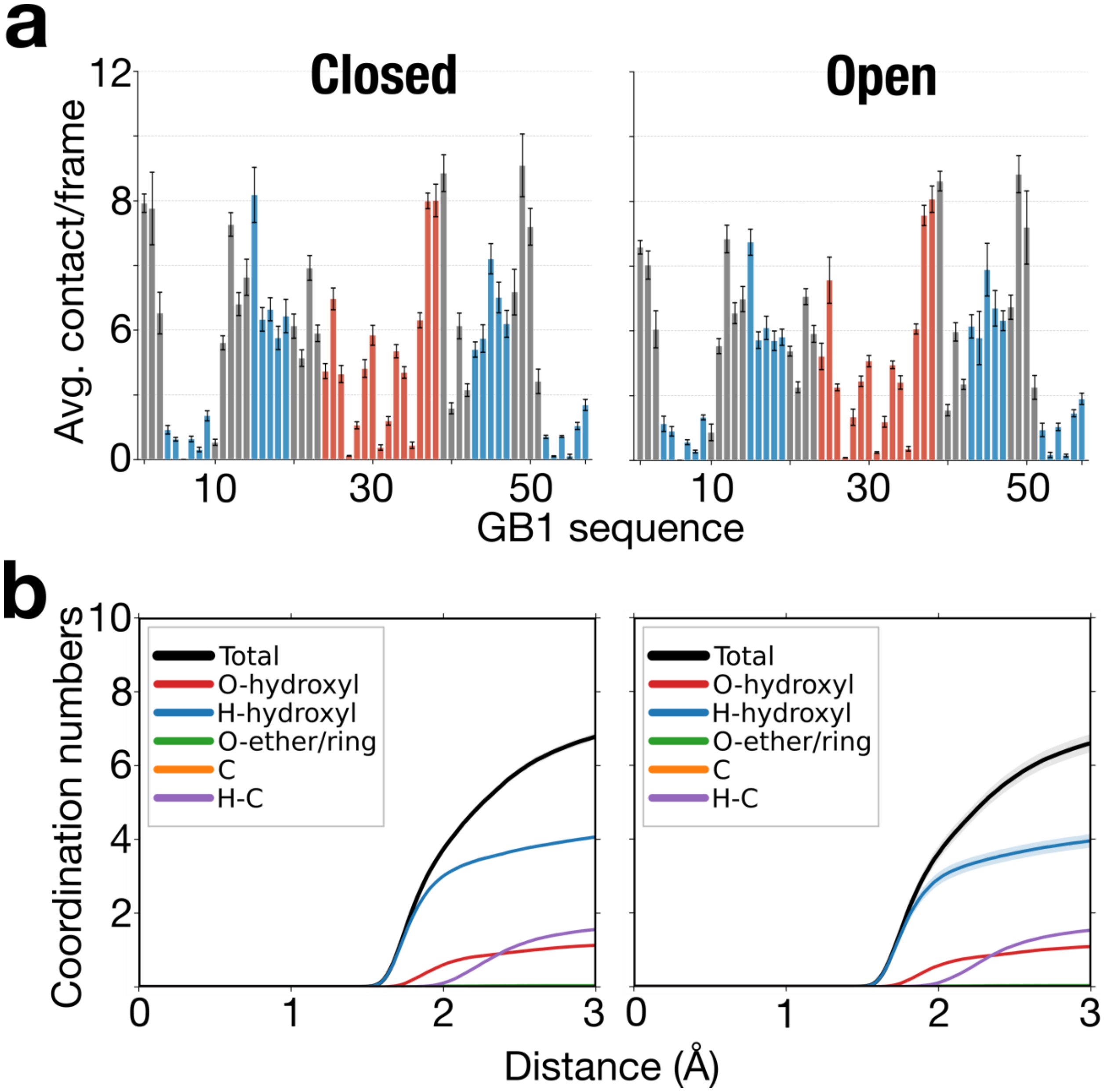


**Figure S15.** Ficoll-like interaction with GB1. (**a**) Average total contacts per GB1 residue ± SEM in the presence of 300 mg/mL Ficoll-like for the closed-core (left) and open-core (right) conformations. (**b**) Coordination numbers of Ficoll-like around GB1 for the closed-core (left) and open-core (right) conformations, with the total distribution in black and its decomposition according to the chemical nature of the interacting atoms.

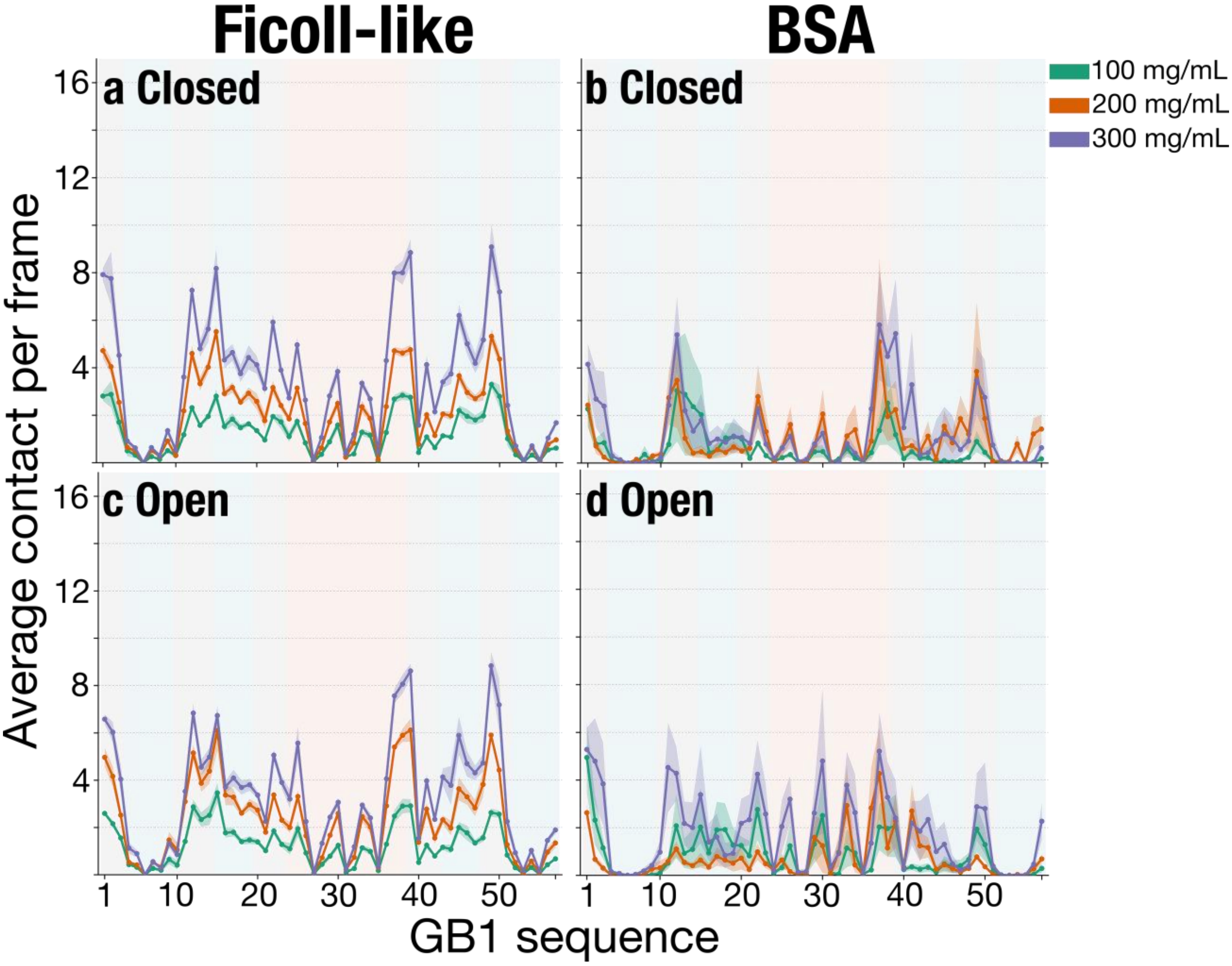


**Figure S16.** The number contacts between GB1 and a crowding in function of the crowder concentration. Left, in the presence of Ficoll-like. Right, in the presence of BSA. SEM is shown.

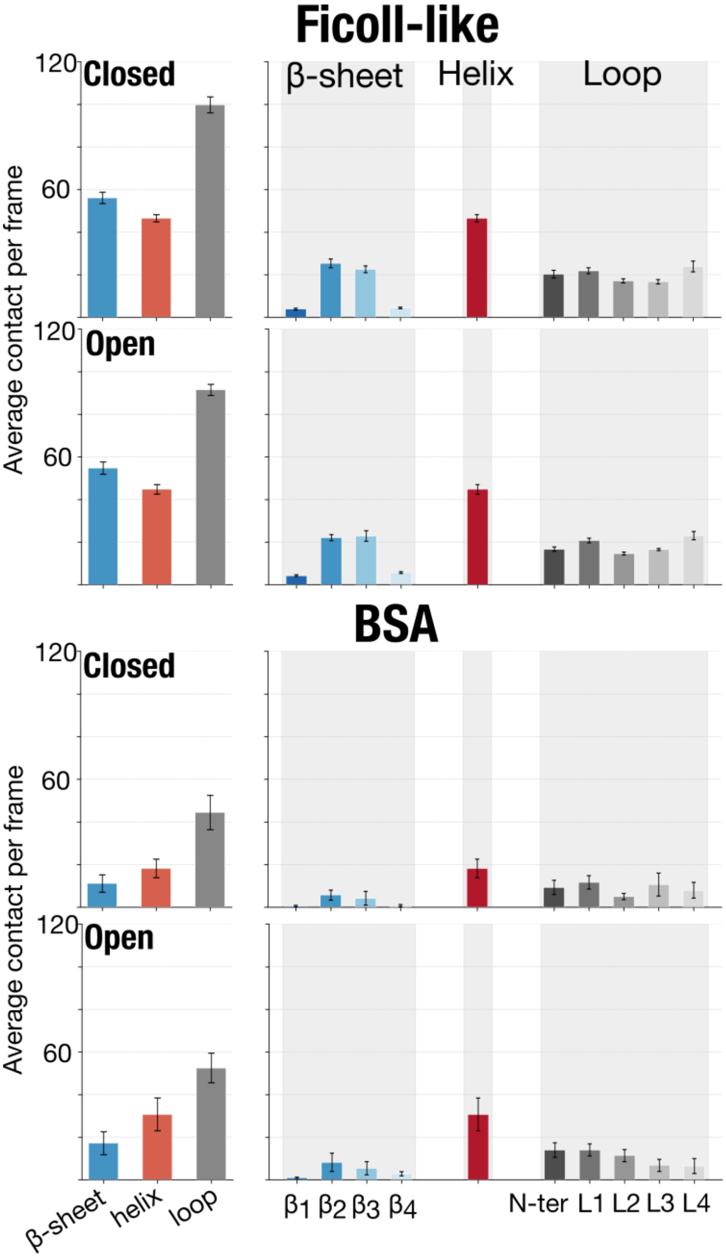


**Figure S17.** Crowder contacts by GB1 secondary structure. Crowder contacts by GB1 β-sheet, helices, loops are represented respectively in blue, red and grey. The SEM is shown.

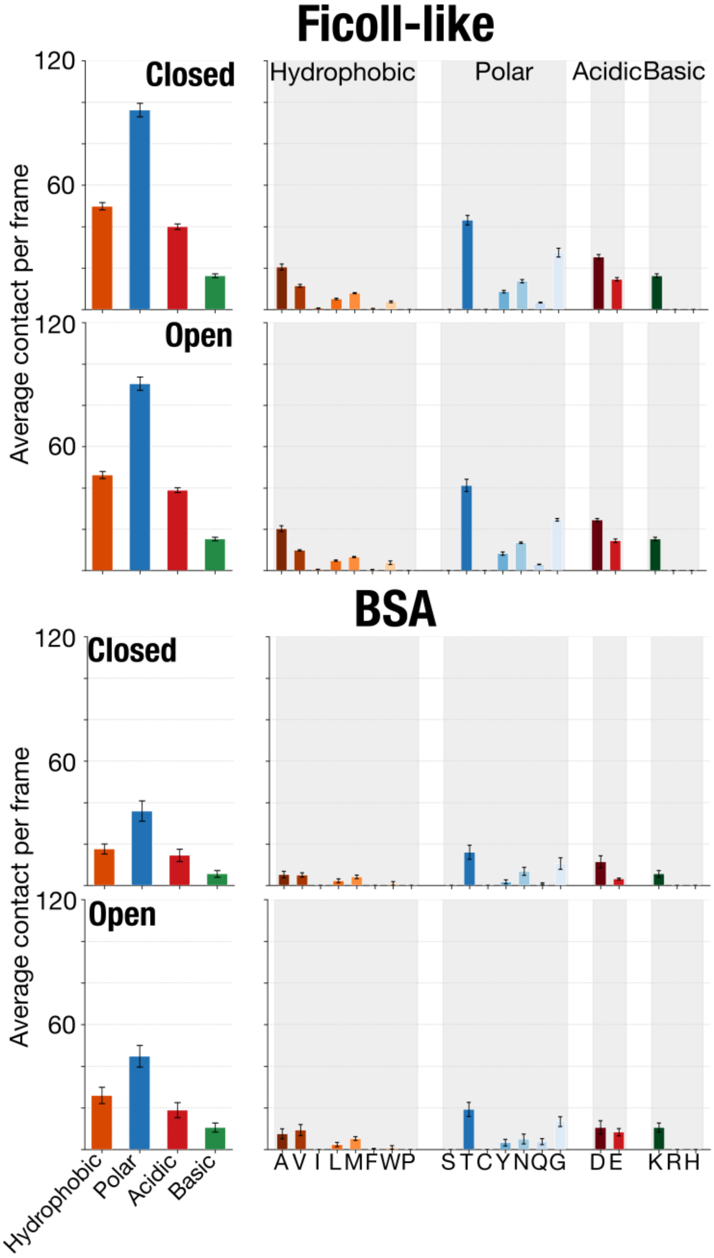


**Figure S18.** Crowder contacts by GB1 amino acid type. Crowder contacts by GB1 hydrophobic, polar, acidic and basic amino acids are represented respectively in orange, blue, red and green. The SEM is shown.

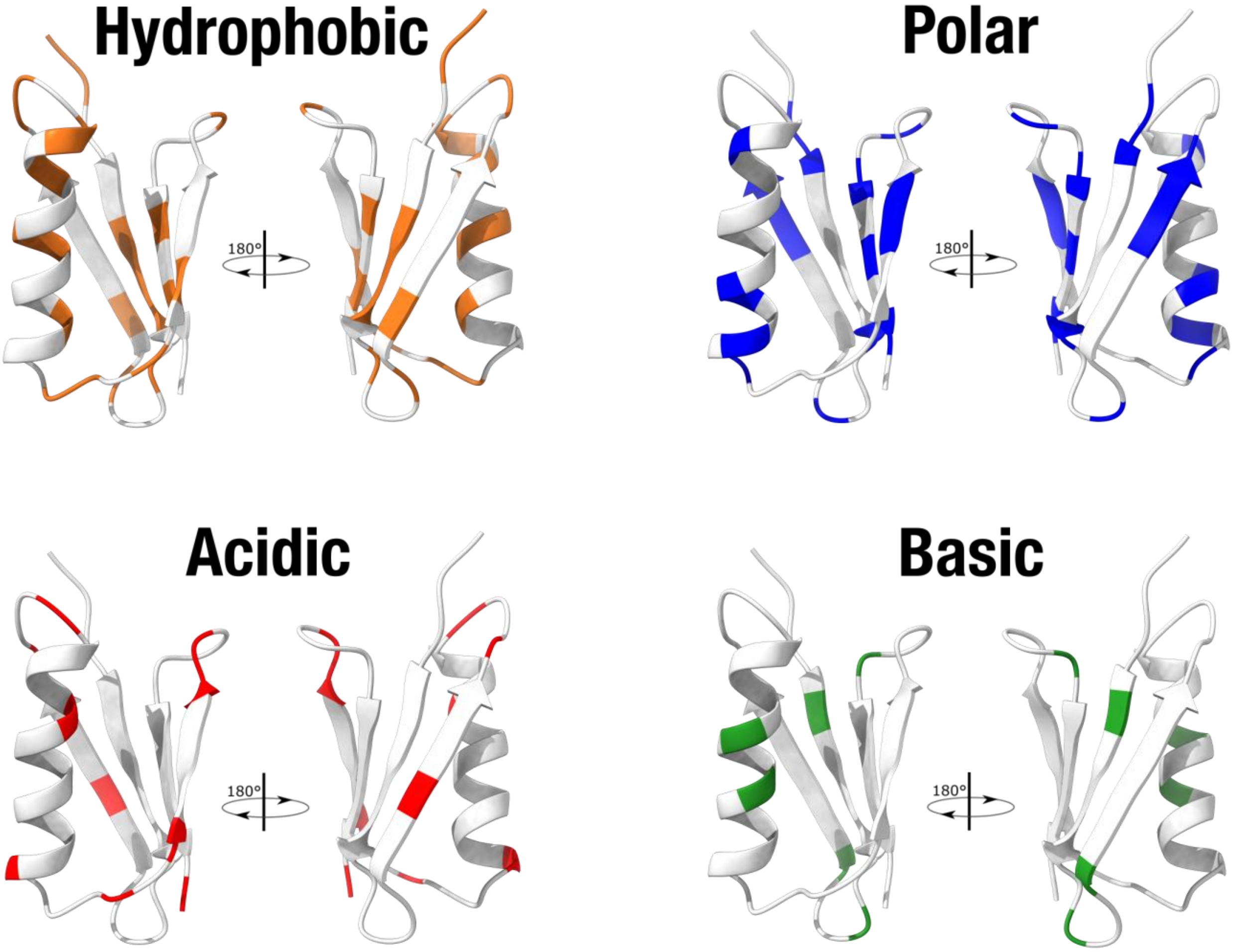


**Figure S19.** Amino acid types highlighted on the GB1 structure. Hydrophobic, polar, acidic and basic amino acids are represented respectively in orange, blue, red and green on the GB1 structure.

### References


(1) Ikeya, T.; Hanashima, T.; Hosoya, S.; Shimazaki, M.; Ikeda, S.; Mishima, M.; Güntert, P.; Ito, Y. Improved in-cell structure determination of proteins at near-physiological concentration. *Sci. Rep.* **2016**, *6*, 38312

(2) Hamatsu, J.; O’Donovan, D.; Tanaka, T.; Shirai, T.; Hourai, Y.; Mikawa, T.; Ikeya, T.; Mishima, M.; Boucher, W.; Smith, B. O. High-resolution heteronuclear multidimensional NMR of proteins in living insect cells using a baculovirus protein expression system. *J. Am. Chem. Soc.* **2013**, *135*, 1688-1691

(3) Holland, D. J.; Bostock, M. J.; Gladden, L. F.; Nietlispach, D. Fast multidimensional NMR spectroscopy using compressed sensing. *Angew. Chem. Int. Ed.* **2011**, *50*, 6548-6551

(4) Vranken, W. F.; Boucher, W.; Stevens, T. J.; Fogh, R. H.; Pajon, A.; Llinas, M.; Ulrich, E. L.; Markley, J. L.; Ionides, J.; Laue, E. D. The CCPN data model for NMR spectroscopy: development of a software pipeline. *Proteins: Struct., Funct., Bioinf.* **2005**, *59*, 687-696

(5) Takahashi, H.; Nakanishi, T.; Kami, K.; Arata, Y.; Shimada, I. A novel NMR method for determining the interfaces of large protein–protein complexes. *Nat. Struct. Biol.* **2000**, *7*, 220-223

(6) Güntert, P.; Buchner, L. Combined automated NOE assignment and structure calculation with CYANA. *J. Biomol. NMR* **2015**, *62*, 453-471

(7) Shen, Y.; Bax, A. Protein backbone and sidechain torsion angles predicted from NMR chemical shifts using artificial neural networks. *J. Biomol. NMR* **2013**, *56*, 227-241

(8) Case, D. A.; Cheatham III, T. E.; Darden, T.; Gohlke, H.; Luo, R.; Merz Jr, K. M.; Onufriev, A.; Simmerling, C.; Wang, B.; Woods, R. J. The Amber biomolecular simulation programs. *J. Comput. Chem.* **2005**, *26*, 1668-1688

(9) Tian, C.; Kasavajhala, K.; Belfon, K. A.; Raguette, L.; Huang, H.; Migues, A. N.; Bickel, J.; Wang, Y.; Pincay, J.; Wu, Q. ff19SB: amino-acid-specific protein backbone parameters trained against quantum mechanics energy surfaces in solution. *J. Chem. Theory Comput.* **2020**, *16*, 528-552

(10) Izadi, S.; Anandakrishnan, R.; Onufriev, A. V. Building water models: a different approach. *J. Phys. Chem. Lett.* **2014**, *5*, 3863

(11) Jo, S.; Kim, T.; Iyer, V. G.; Im, W. CHARMM-GUI: a web-based graphical user interface for CHARMM. *J. Comput. Chem.* **2008**, *29*, 1859-1865

(12) Bujacz, A. Structures of bovine, equine and leporine serum albumin. *Acta Crystallogr., Sect. D: Biol. Crystallogr.* **2012**, *68*, 1278-1289

(13) Ostrowska, N.; Feig, M.; Trylska, J. Varying molecular interactions explain aspects of crowder-dependent enzyme function of a viral protease. *PLoS Comput. Biol.* **2023**, *19*, e1011054

(14) Humphrey, W.; Dalke, A.; Schulten, K. VMD: visual molecular dynamics. *J. Mol. Graph.* **1996**, *14*, 33-38

(15) Kern, N. R.; Lee, J.; Choi, Y. K.; Im, W. CHARMM-GUI Multicomponent Assembler for modeling and simulation of complex multicomponent systems. *Nat. Commun.* **2024**, *15*, 5459

(16) Jorgensen, W. L.; Chandrasekhar, J.; Madura, J. D.; Impey, R. W.; Klein, M. L. Comparison of simple potential functions for simulating liquid water. *J. Chem. Phys.* **1983**, *79*, 926-935

(17) Price, D. J.; Brooks III, C. L. A modified TIP3P water potential for simulation with Ewald summation. *J. Chem. Phys.* **2004**, *121*, 10096-10103

(18) Huang, J.; Rauscher, S.; Nawrocki, G.; Ran, T.; Feig, M.; De Groot, B. L.; Grubmüller, H.; MacKerell Jr, A. D. CHARMM36m: an improved force field for folded and intrinsically disordered proteins. *Nat. Methods* **2017**, *14*, 71-73

(19) Jung, J.; Kasahara, K.; Kobayashi, C.; Oshima, H.; Mori, T.; Sugita, Y. Optimized hydrogen mass repartitioning scheme combined with accurate temperature/pressure evaluations for thermodynamic and kinetic properties of biological systems. *J. Chem. Theory Comput.* **2021**, *17*, 5312-5321

(20) Jung, J.; Yagi, K.; Tan, C.; Oshima, H.; Mori, T.; Yu, I.; Matsunaga, Y.; Kobayashi, C.; Ito, S.; Ugarte La Torre, D. GENESIS 2.1: High-performance molecular dynamics software for enhanced sampling and free-energy calculations for atomistic, coarse-grained, and quantum mechanics/molecular mechanics models. *J. Phys. Chem. B* **2024**, *128*, 6028-6048

(21) Matsubara, D.; Kasahara, K.; Dokainish, H. M.; Oshima, H.; Sugita, Y. Modified protein-water interactions in CHARMM36m for thermodynamics and kinetics of proteins in dilute and crowded solutions. *Molecules* **2022**, *27*, 5726

(22) McGibbon, R. T.; Beauchamp, K. A.; Harrigan, M. P.; Klein, C.; Swails, J. M.; Hernández, C. X.; Schwantes, C. R.; Wang, L.-P.; Lane, T. J.; Pande, V. S. MDTraj: a modern open library for the analysis of molecular dynamics trajectories. *Biophys. J.* **2015**, *109*, 1528-1532

(23) Gowers, R.; Linke, M.; Barnoud, J.; Reddy, T. JE, Melo MN, Seyler SL, Domanski J., Dotson D. L., Buchoux S., Kenney IM, Beckstein O.: MDAnalysis: A python package for the rapid analysis of molecular dynamics simulations. *Proceedings of the 15th Python in Science Conference*, 2016 pp 98-105.

(24) Michaud-Agrawal, N.; Denning, E. J.; Woolf, T. B.; Beckstein, O. MDAnalysis: a toolkit for the analysis of molecular dynamics simulations. *J. Comput. Chem.* **2011**, *32*, 2319-2327

(25) Goddard, T. D.; Huang, C. C.; Meng, E. C.; Pettersen, E. F.; Couch, G. S.; Morris, J. H.; Ferrin, T. E. UCSF ChimeraX: Meeting modern challenges in visualization and analysis. *Protein Sci.* **2018**, *27*, 14-25

(26) Pettersen, E. F.; Goddard, T. D.; Huang, C. C.; Meng, E. C.; Couch, G. S.; Croll, T. I.; Morris, J. H.; Ferrin, T. E. UCSF ChimeraX: Structure visualization for researchers, educators, and developers. *Protein Sci.* **2021**, *30*, 70-82

(27) Meng, E. C.; Goddard, T. D.; Pettersen, E. F.; Couch, G. S.; Pearson, Z. J.; Morris, J. H.; Ferrin, T. E. UCSF ChimeraX: Tools for structure building and analysis. *Protein Sci.* **2023**, *32*, e4792

(28) Guerra, J. V. d. S.; Ribeiro-Filho, H. V.; Jara, G. E.; Bortot, L. O.; Pereira, J. G. d. C.; Lopes-de-Oliveira, P. S. pyKVFinder: an efficient and integrable Python package for biomolecular cavity detection and characterization in data science. *BMC Bioinform.* **2021**, *22*, 607

(29) Martinez, L.; Shimizu, S. Molecular interpretation of preferential interactions in protein solvation: a solvent-shell perspective by means of minimum-distance distribution functions. *J. Chem. Theory Comput.* **2017**, *13*, 6358-6372

(30) Martínez, L. ComplexMixtures. jl: Investigating the structure of solutions of complex-shaped molecules from a solvent-shell perspective. *J. Mol. Liq.* **2022**, *347*, 117945
